# ZNF638 protects long neural genes from passenger retroelements

**DOI:** 10.64898/2026.12.01.770484

**Authors:** Agnes Lee Chen Ong, Symela Koutounidou, Ninoslav Pandiloski, Anaïs Larue, Majid Pahlevan Kakhki, Lara Kular, Fereshteh Dorazehi, Eva Pulici, Angelos Katsikas, Sylvie V.M. Tesson, Daniil Prigozhin, Maja Jagodic, Christopher H. Douse

**Author notes:** These authors contributed equally (Symela Koutounidou, Ninoslav Pandiloski, Anaïs Larue).

## Abstract

Retroelements such as LINE-1 retrotransposons (L1s) and endogenous retroviruses (ERVs) are embedded in the complex transcriptomes of somatic human tissues including the brain. While their promoters are silenced by heterochromatin early in development, retroelements nested in introns on the sense strand are transcribed as part of genic pre-mRNA. Such ‘passenger’ retroelements harbour potential to influence expression and mRNA processing at thousands of genes, but how these effects are mitigated, and the crosstalk with heterochromatin formation, is unknown. Here we identify zinc finger protein 638 (ZNF638), associated with multiple neurological traits, as a central regulator of passenger retroelements in the neural lineage. ZNF638 is a conserved, vertebrate-specific factor necessary for HUSH-MORC2-dependent heterochromatin formation at full-length L1s. We show that ZNF638 binds to thousands of passenger retroelements, protecting long neural genes from cryptic termination and mis-processing. This protective function, and association of ZNF638 with sense retroelement transcripts, are dependent on its low complexity arginine-serine rich (RS) domain. Together our results identify a mechanism for vertebrate genomes to cope with intronic retroelement load and place ZNF638 at the heart of retroelement control in the neural lineage, a protective activity that is likely essential for brain development and function.

## Introduction

Healthy brain development and function require controlled expression of long neural genes, a key component of which is the accurate processing of long introns. In the human genome, around half of intronic sequences are occupied by retroelements, mobile genetic elements copied and pasted *via* an RNA intermediate. Human retroelements include endogenous retroviruses (ERVs), retrotransposons called short and long interspersed nuclear elements (SINEs and LINEs), and retrogenes and processed pseudogenes, where genic mRNA has been reverse-transcribed and re-integrated at new locations. Intronic retroelements have the potential to influence transcription and RNA processing as sources of enhancers and alternative promoters, and of cryptic splice sites and termination signals. Open reading frames derived from retroelements may be exonized. Over evolutionary timescales these sequences are therefore a rich source of genetic novelty.^1–3^ However, such benefit is balanced against their potentially deleterious effects on gene expression. When intronic retroelements lie on the same strand as the host gene – which in this study we term ‘passenger’ retroelements – their splicing and termination signals should be ignored to avoid gene trapping, aberrant splicing and/or intron retention.^4–6^ Retroelements also attract epigenetic regulators that modify local chromatin structure, in particular *via* the formation of heterochromatin characterized by low accessibility, high nucleosome density and trimethylation of lysine 9 in histone H3 (H3K9me3). Whether and how heterochromatin influences such mRNA processing events is not well understood but should be particularly relevant in neural genes characterized by long introns, high transcriptome complexity and dynamic heterochromatin.^7,8^ Indeed, aberrant RNA processing and heterochromatin regulation have emerged as molecular phenotypes broadly implicated in human neurological diseases.^9–12^

A central chromatin regulator of transcribed retroelements, particularly LINE-1 retrotransposons (hereafter L1s), is the human silencing hub (HUSH)-MORC2 corepressor.^13–16^ The core HUSH complex is composed of three core proteins: TASOR, MPP8 and Periphilin, which recruit the nuclear ATPase MORC2 and H3K9me3 writer SETDB1 to maintain heterochromatin. RNA binding of A-rich sense L1 transcripts by Periphilin is thought to initiate HUSH-dependent silencing of retroelements in response to nascent transcriptional activity.^17–19^ In recent work, we have shown that HUSH is agnostic to the source of this transcriptional activity: whether it is retroelement-derived (as in evolutionarily-young L1s with intact, demethylated promoters) or part of genic pre-mRNA (as in passenger sequences).^20,21^ As such passenger L1s form a major fraction of HUSH-MORC2 targets in differentiated cellular contexts such as neural progenitor cells (NPCs).^20^ Apart from acting as a scaffold for heterochromatin regulators, HUSH also interacts with components of the RNA processing machinery to limit target expression.^16,22,23^ For example, the NEXT complex and the CNOT1 RNA degradation pathways are thought to act on HUSH-repressed retroelements and viral sequences.^22,23^

Viral silencing by HUSH is dependent on nuclear protein ZNF638 (also called NP220).^24^ ZNF638 is a matrin-type zinc finger protein with annotated DNA- and RNA-binding domains that recruits HUSH to cytidine clusters in viral long terminal repeat (LTR) dsDNA, leading to heterochromatinization and transcriptional silencing.^24,25^ Despite the similarities between retroelement and viral silencing mechanisms, a DNA-dependent HUSH recruitment mechanism proposed for ZNF638/NP220 has been described as ‘non-canonical’, set against the ‘canonical’ RNA-dependent HUSH recruitment mechanism active at endogenous retroelements.^26^ And, while HUSH interacts with ZNF638 at steady state according to proteomic screens in cancer cells,^16,27,28^ the functional role of ZNF638 in HUSH-MORC2-dependent silencing outside of viral infection is unresolved. ZNF638 was recently proposed to be a gatekeeper for viral mimicry-induced immune responses in glioma,^29^, co-precipitates with L1 RNA-binding protein SAFB,^6^ and was reported to interact with splicing regulators in nuclear speckles of mouse adipocytes.^30^ ZNF638 is widely expressed in human tissues including the brain, and polymorphisms at the *ZNF638* locus have been recently associated with neurological traits including depression, cognition and multiple sclerosis (MS) severity.^31–33^ Despite these observations, the function of ZNF638 in the neural lineage and its putative role in retroelement silencing remain open questions.

In this study we identify ZNF638 as a central regulator of passenger retroelements including L1s and ERVs in human NPCs (hNPCs). ZNF638 is required for HUSH-dependent H3K9me3 and recruitment of MORC2 specifically over passenger L1s, but not HUSH-MORC2-targeted protein-coding genes. We find that ZNF638 binds to passenger retroelements and protects the hNPC transcriptome from cryptic termination and mis-splicing of these sequences, an activity we show is dependent on its conserved, low complexity RNA binding domain. Together our results identify a vertebrate-specific mechanism to cope with intronic retroelement load and put ZNF638 at the heart of retroelement transcriptional control in the human neural lineage.

## Results

### Abundance and epigenetic regulation of passenger retroelements

We first charted the contribution of retroelements to intronic sequences genome-wide by calculating occupancy and integration number of LINEs, SINEs, LTR elements, SINE-VNTR-Alu (SVA) retrotransposons and processed pseudogenes/retrogenes in the hg38 reference (**Figure 1A**). We also included in the analysis DNA transposons, which are not retroelements but are also interspersed repeats with comparable gene regulatory potential. Intronic retroelements and DNA transposons of all classes are more abundant on the opposite (antisense, n=1,625,001) strand with respect to the host gene compared to those lying on the same (sense, n=1,298,190) strand, as described in early drafts of mammalian genomes.^34^ Those intronic sequences in the sense orientation are the focus of this study, hereafter referred to as *passenger retroelements*. Retroelements including passenger retroelements are significantly more abundant in introns of brain-enriched genes, an accumulation that reflects (and has likely contributed to) the longer overall gene architecture and high transcriptome complexity of this tissue (**Figure 1B**). Globally, 96% (27,435/28,603) of multi-exon genes contain at least one intronic retroelement.

**Figure 1.**
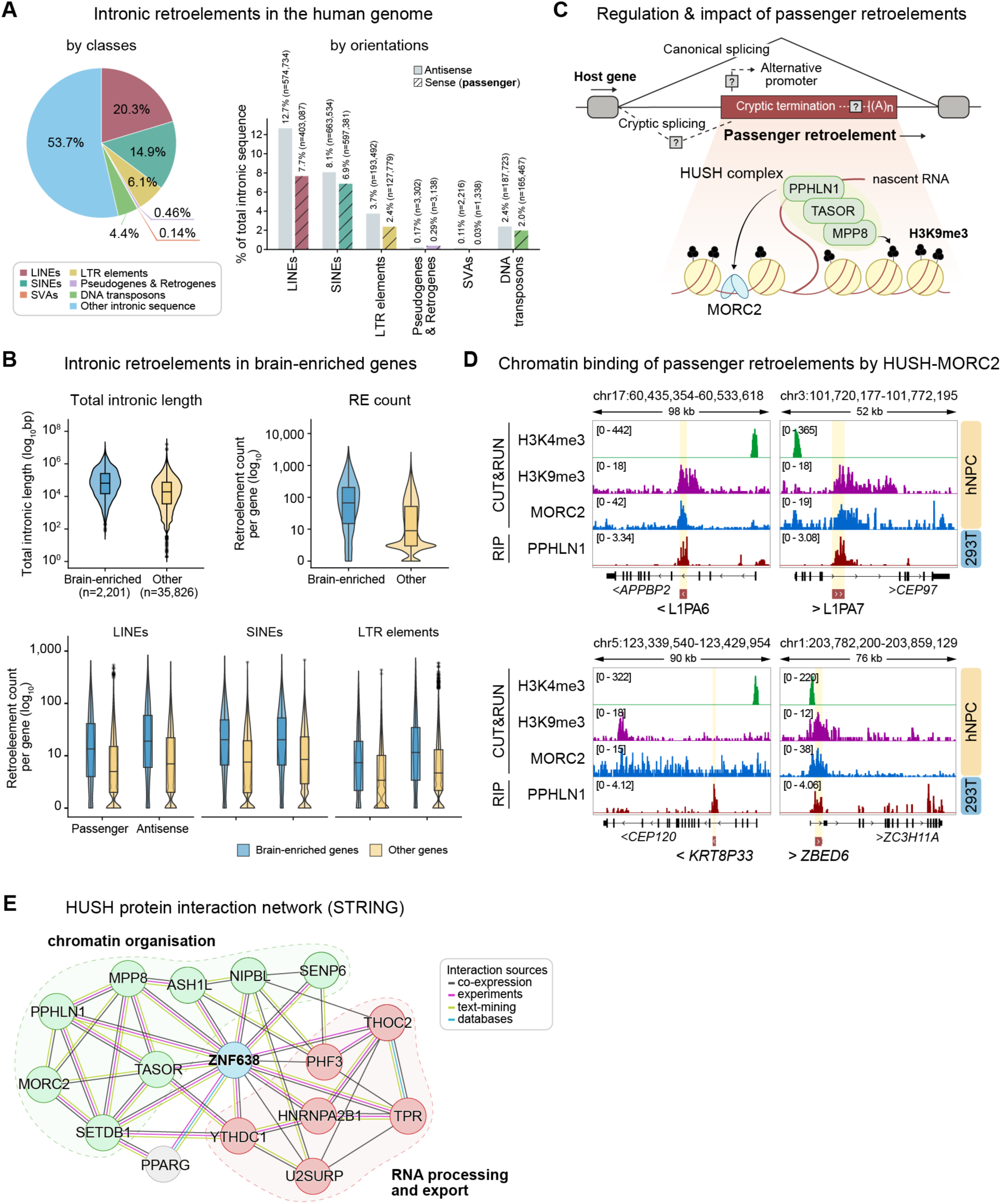
Intronic occupancy and regulation of passenger retroelements in the human genome. **(A)** Retroelement distribution in introns of the human reference genome (hg38) based on repeat class (left) and divided by antisense and sense (here termed ‘passenger’) orientations with reference to host genes. **(B)** Characterisation of intronic retroelements in brain-enriched and other intron-containing human genes. Violin plots showing the distribution of total intronic length (top left), retroelement (RE) count per gene (top right) and passenger and antisense retroelement count per gene (bottom) for LINEs, SINEs and LTR elements. Box plots indicate the median (central line) and interquartile range (IQR; box boundaries) with whiskers extending +1.5 IQR from first and third quartile. **(C)** Schematic illustration of canonical splicing event (solid lines) and potential transcriptional deregulation of host gene resulting from the presence of passenger retroelements. Transcribed passenger retroelements are typically bound by HUSH-MORC2, often correlated with H3K9me3 heterochromatin (inset). **(D)** Passenger retroelements in transcribed genes are bound by HUSH and MORC2 and show elevated levels of H3K9me3. Active genes are marked by H3K4me3-positive promoters. Periphilin (PPHLN1) binding data from published RIP-seq in HEK293T cells (Seczynska et al. 2022)^19^; H3K4me3, H3K9me3 and MORC2 binding from published CUT&RUN in (Pandiloski et al. 2024)^20^. **(E)** Protein-protein interaction network of HUSH from STRING database (v12.0) in which ZNF638 occupies a central position, with links to both chromatin regulation and RNA processing functional annotations.

The bias against passenger retroelements compared to those on the antisense strand, particularly apparent for LINE sequences, suggests selection over evolutionary timescales and highlights a potential for deleterious effects on gene expression. Indeed, while they are a rich potential source of genetic novelty on evolutionary timescales, passenger retroelements contain alternative promoters, cryptic splice sites and termination signals, and are often associated with H3K9me3-heterochromatin even when located in actively transcribed genes. Together, these features have potential to influence transcription and mRNA processing (**Figure 1C**). A central epigenetic regulator of passenger retroelements in somatic mammalian cells is the HUSH complex, which has a well-described enrichment at L1 elements, the most abundant retroelement family in terms of genomic occupancy in humans. The canonical model of HUSH recruitment is initiated by nascent RNA binding by Periphilin, typically (but not always) accompanied by heterochromatin formation *via* the deposition of SETDB1-dependent H3K9me3 and recruitment of the chromatin-compacting ATPase MORC2.^19^ We previously profiled HUSH-MORC2-dependent heterochromatin in a human neural progenitor cell (hNPC) model, demonstrating a pronounced enrichment of H3K9me3 and MORC2 at passenger L1s in introns of actively-transcribed, long neural genes such as *CEP97* and *APPBP2* (**Figure 1D, Supplementary Fig. 1**).^20^ We also identified the HUSH-MORC2-H3K9me3 axis at other passenger elements, for example *ZBED6*, a nested gene derived from a DNA transposon that lies within the *ZCH311A* gene. Pseudogenes and retrogenes, bound by Periphilin according to published RNA immunoprecipitation (RIP)-sequencing data,^19^ were not enriched with H3K9me3 or MORC2 in our hNPC data, suggestive of H3K9me3-independent HUSH activity at certain retroelements.

### ZNF638 is highly conserved, constitutively expressed and associated with neurological traits in humans

To identify putative factors that support HUSH activity at intronic retroelements, we conducted a literature search of protein interactors aided by the STRING interactome database (v12.0), identifying two major classes of proteins with annotated functions in chromatin organization and RNA processing and export (**Figure 1E**).^35^ ZNF638, a matrin-type zinc finger protein with known function in HUSH-dependent silencing of viral genomes, belongs to both classes and sits at the core of the network. We and others previously identified this protein as an interactor of HUSH in cancer cell lines at steady state, although its function was not characterized.^16,27,28^ The predominant proteoform of human ZNF638 is a 220 kDa nuclear protein (hence its alternative name, NP220) with 1978 amino acid residues.^24,25^ Its domain structure resembles that of RNA binding proteins involved in splicing such as MATR3 and RBM20, consisting of an arginine/serine-rich low complexity region (RS), three tandem RNA recognition motifs (RRMs), a DNA binding (DB) domain with documented preference for binding cytidine clusters (CCCCC/G) and a matrin-type C2H2 zinc finger (ZF) domain (**Figure 2A**).^24,25,30^ Evolutionary analysis of the full-length human ZNF638 protein sequence identified that, as observed for core HUSH component TASOR,^36^ ZNF638-like orthologues are present across jawed vertebrates, with strikingly high conservation among mammals relative to other vertebrate classes (**Figure 2B**). In line with a critical function, the gene is highly intolerant to loss of function in the human population: analysis of *ZNF638* variants in the gnomAD database (v4.1.1) from 807,162 individuals revealed a complete absence of individuals with homozygous predicted loss-of-function (pLoF) variants and high constraint metrics for heterozygous pLoF alleles (observed/expected (o/e) ratio = 0.24; 90% confidence interval: 0.19 – 0.30) (**Figure 2C**).^37^ Homozygous *Zfp638* knockout mice exhibit embryonic or pre-weaning lethality.^38^ Furthermore, *ZNF638* is broadly expressed across adult human tissues, with particularly high expression in cerebellar and reproductive tissues (**Figure 2D**). In the brain, *ZNF638* is robustly transcribed among all cell types (**Supplementary Fig. 2A**).^39^ Accordingly, we observed high *ZNF638* promoter activity in the human brain using in house histone H3 lysine 4 trimethylation (H3K4me3) CUT&RUN datasets from bulk fetal tissue and fluorescence-activated nuclear sorted (FANS) neurons from post-mortem tissue (**Supplementary Fig. 2B**).^40^

**Figure 2.**
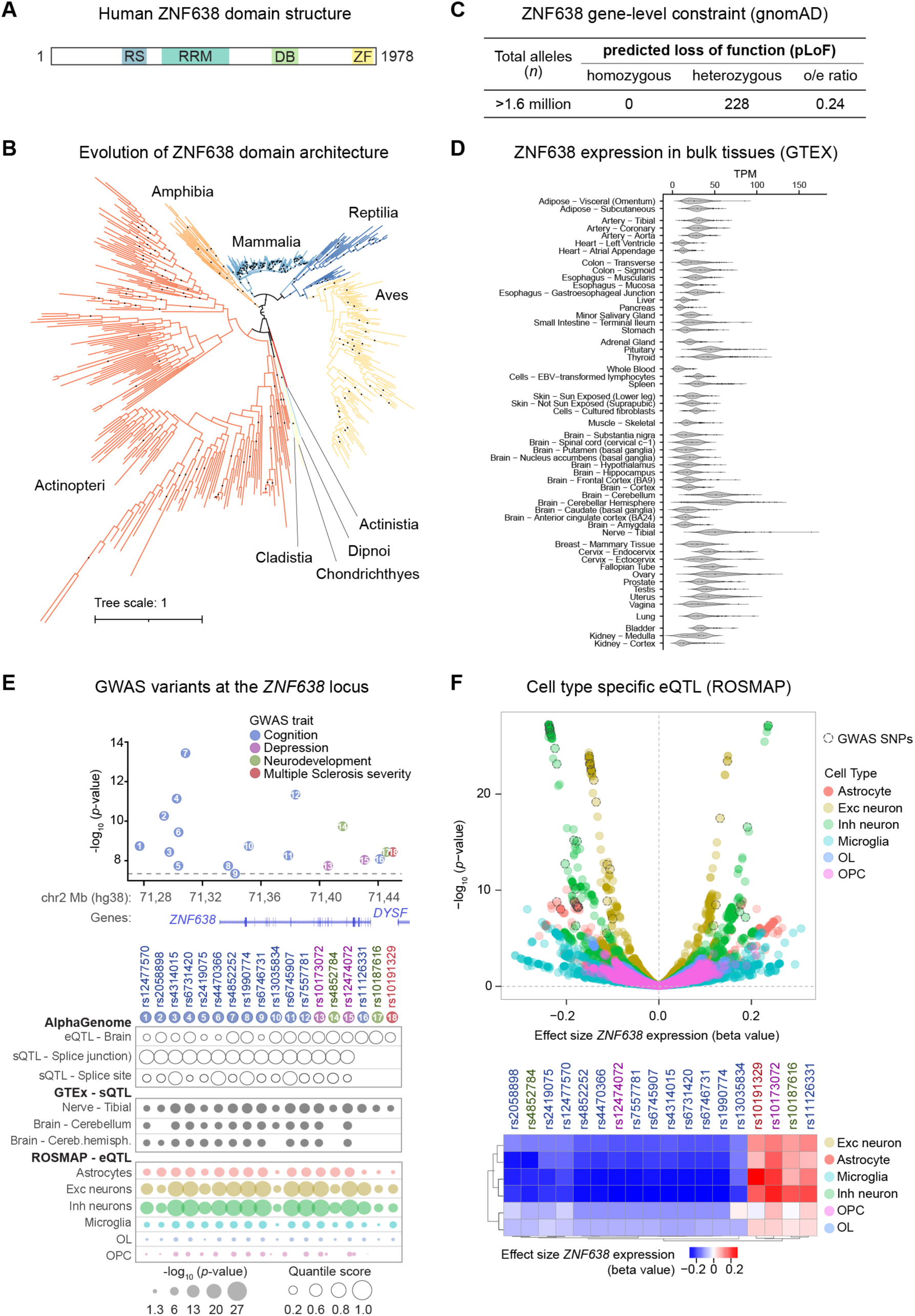
ZNF638 is highly conserved, constitutively expressed and associated with neurological traits in humans. **(A)** Schematic representation of full length ZNF638 protein with four regions marked (RS: arginine/serine-rich, RRM: tandem RNA recognition motifs, DB: DNA binding domain and ZF: matrin-type zinc finger domain). **(B)** Phylogenetic tree of ZNF638 domain architecture among nine vertebrate classes. Nodes (black dots) represent the last common ancestors where lineages split, and branches (solid lines) represent the evolutionary lineages of a species. **(C)** ZNF638 gene-level constraint in human population from the Genome Aggregate Database. o/e: observed/expected ratio. **(D)** *ZNF638* expression in bulk tissue from the adult Genotype-Tissue Expression (GTEx) database. **(E)** Integrated regulatory map of the *ZNF638* locus (chr2:71.28-71.44 Mb, hg38). Manhattan-style plot of 18 GWAS-associated SNPs identified within a ±1 Mb window of *ZNF638*, coloured by associated trait; dashed line indicates the genome-wide significance threshold (top). Bubble plots summarizing predicted and empirical regulatory effects for the same 18 SNPs across three data sources, AlphaGenome predictions (eQTL-brain, splice-junction usage, splice-site usage), GTEx v8 splicing QTLs (Nerve-Tibial, Brain-Cerebellum, Brain-Cerebellar Hemisphere), and ROSMAP cell-type-resolved eQTLs (bottom). Bubble size denotes −log(*p*-value) for ROSMAP and GTEx and quantile score for AlphaGenome. **(F)** Cell-type-specific effects of GWAS SNPs on bulk *ZNF638* expression in ROSMAP. Volcano plot of effect size (beta) versus −log(*p*-value) for *ZNF638* eQTLs across six brain cell types; the 18 GWAS-associated SNPs are outlined (top). Heatmap of *ZNF638* expression effect sizes (beta) for each of the 18 SNPs across the six cell types (rows), hierarchically clustered, showing that rs11126331, rs10187616, rs10173072, and rs10191329 are associated with increased expression (bottom). Exc: excitatory, Inh: inhibitory, OL: oligodendrocyte, OPC: oligodendrocyte precursor cells.

We next systematically characterized the genetic architecture of the *ZNF638* locus, curating genome-wide association study (GWAS) signals for neurological traits within a ±1 Mb interval of the gene, identifying 18 associated single-nucleotide polymorphisms (SNPs) (**Figure 2E**). Most of these variants were in high linkage disequilibrium (LD) and clustered within shared LD blocks, suggesting that they may represent correlated rather than independent association signals (**Supplementary Fig. 2C**). The variants were linked to a range of neurological phenotypes including cognitive performance, depression and neurodevelopmental traits, and included rs10191329, recently associated with MS severity.^31^ We also noted the presence of two full-length, intact intronic retroelements in the *ZNF638* gene itself: a passenger human endogenous retrovirus K (HERVK) element with its flanking LTR22E sequences, and an antisense human-specific L1 (L1HS) insertion. Both elements have chromatin state annotations consistent with alternative promoter or enhancer activity in published epigenomic profiling studies.^41^ The promoter of the L1HS insertion is particularly active across brain tissue samples (fetal and adult) and cerebral organoids, and thus represents a putative human-specific *cis*-regulatory element (**Supplementary Fig. 2B**).^40,42^ How these retroelements drive alternative isoforms and/or tune expression of *ZNF638* in the human brain and other tissues warrants further investigation.

To evaluate whether GWAS variants at the *ZNF638* locus influence gene expression at the transcript level, we performed cell-type-specific expression quantitative trait locus (eQTL) analysis using ROSMAP data across six major brain cell types: microglia, inhibitory neurons, excitatory neurons, oligodendrocytes, oligodendrocyte precursor cells and astrocytes (**Figure 2E,F**).^43,44^ We found that 14 of the 18 SNPs exert significant regulatory effects on *ZNF638* expression, with the strongest signals in neuronal and astrocytic populations (**Figure 2F**). Although most variants were in high LD, their regulatory effects were not uniformly concordant, with both increased and decreased *ZNF638* expression observed across variants and cell types. To complement the eQTL data, we generated AlphaGenome predictions for 18 GWAS-associated SNPs across three regulatory modalities relevant to *ZNF638*: RNA expression, splice junction usage, and splice site usage.^45^ Predicted effects on RNA expression were detected for the majority of the 18 SNPs, consistent with the eQTL signal observed in ROSMAP astrocytes and neurons. Notably, AlphaGenome predictions across the splice junctions and splice site usage modalities were more frequent and generally of larger magnitude than the RNA expression changes across the SNP panel, suggesting that this locus may be more prone to alterations in splicing than to changes in overall transcript abundance. To determine whether the splicing-related regulatory potential predicted by AlphaGenome is reflected in empirical population-level data, we queried Genotype-Tissue Expression (GTEx) splicing QTL (sQTL) data for the same 18-SNP panel.^46^ sQTL associations with *ZNF638* splicing were detected most consistently in tibial nerve samples, with a subset of SNPs also showing associations in the cerebellum (**Figure 2E,F**). These data provide convergent evidence that GWAS variants in the *ZNF638* locus act, at least in part, through modulation of RNA splicing rather than exclusively through changes in total gene expression. Taken together, evolutionary and genetic analysis implicate the *ZNF638* locus and its protein product with an important function in human neurobiology.

### CRISPRi-mediated silencing of ZNF638 in human neural progenitor cells

The expression of ZNF638 in neural tissues, genetic association with human neurological traits and its putative interactions with HUSH led us to investigate the functional impact of ZNF638 in human brain development. We used a CRISPR interference (CRISPRi) strategy to silence *ZNF638* expression in an embryo-derived neuroepithelial like stem cell line SAI2,^47^ hereafter referred to as hNPCs. These hNPCs are a versatile model for studying mechanisms of transcriptional regulation at an early neurodevelopmental timepoint due to their exceptional long-term stability, ability to differentiate to both neurons and glia, and well-established chromatin signatures.^20,47^ Two single guide RNAs (gRNA) were designed to target the transcription start site (TSS) of the predominant isoforms of *ZNF638*, or *lacZ*, a bacterial sequence absent from the human genome, which acted as a non-targeting control. Each gRNA was cloned into a lentiviral backbone carrying a catalytically inactive Cas9 (dCas9) fused to Krüppel-associated box (KRAB) transcriptional repressor domain and green fluorescent protein (GFP) (**Figure 3A**). Ten days post-transduction, GFP-positive cells were sorted and tested for silencing efficiency with RT-qPCR, Western blot and immunocytochemistry (**Figure 3B**). We confirmed efficient and near-complete depletion of ZNF638 transcript and protein levels (**Figure 3C,D, Supplementary Fig. 3A**), correlated with complete loss of H3K4me3 and gain of H3K9me3 over the dCas9-KRAB-targeted *ZNF638* promoter (**Figure 3E**). Despite the loss of ZNF638, hNPCs remained viable in culture and maintained the characteristics of neuroepithelial-like stem cells, both in terms of morphology and expression of neural progenitor markers SOX2 and NESTIN (**Figure 3D, Supplementary Fig. 3B**). Taken together, the results confirmed a high efficiency of *ZNF638* silencing without alteration of cell identity, making this model suitable to explore the putative functions of ZNF638 during human neurodevelopment.

**Figure 3.**
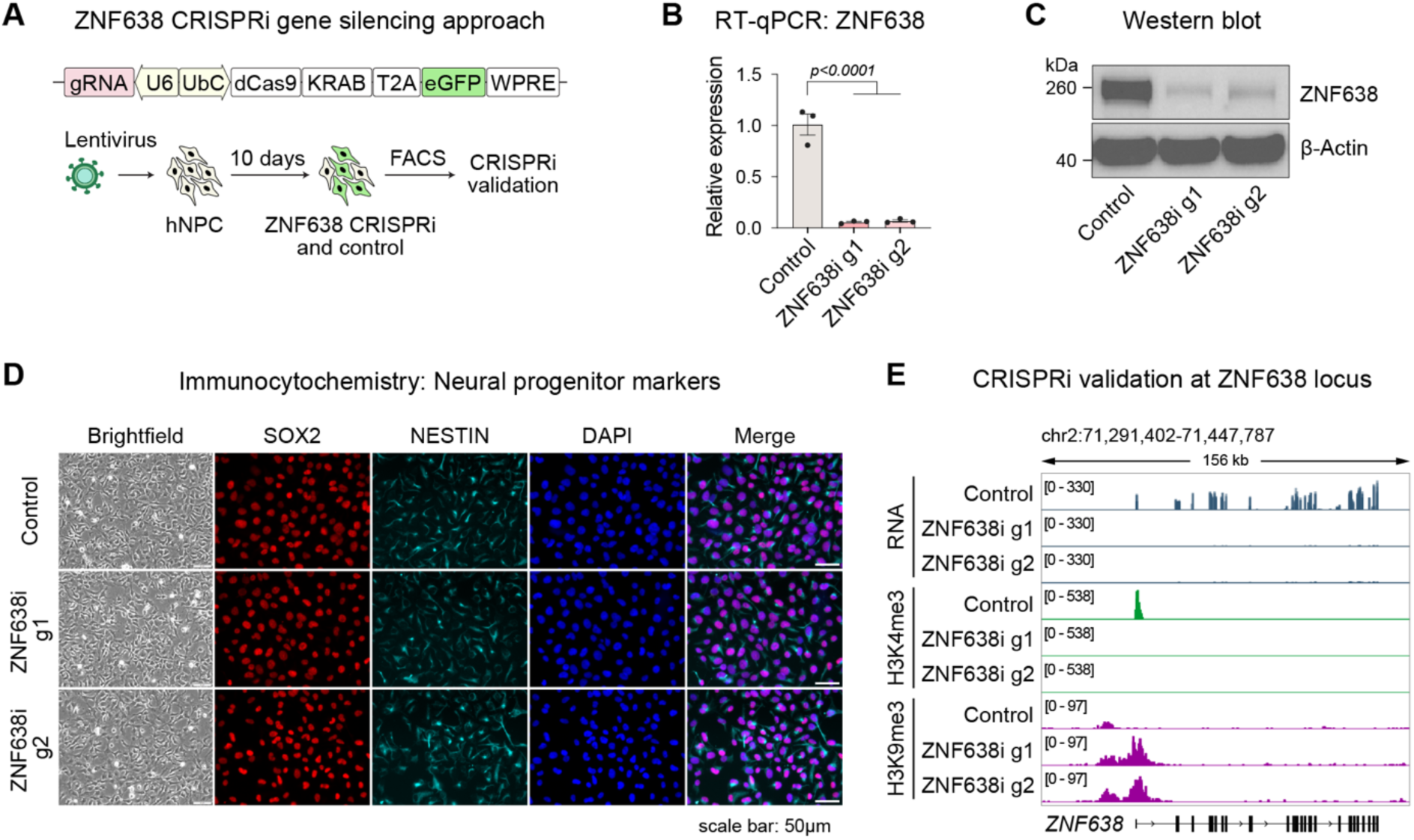
CRISPRi-mediated silencing of ZNF638 in human neural progenitor cells. **(A)** Schematic of CRISPRi experimental workflow to silence ZNF638 in hNPCs. **(B)** ZNF638 mRNA expression levels measured using reverse transcription-quantitative polymerase chain reaction (RT-qPCR), in two lines of ZNF638 CRISPRi generated with two gRNAs (g1 and g2) compared to non-targeting control. **(C)** ZNF638 protein expression with Western blot. **(D)** Brightfield images and immunocytochemistry of transduced hNPCs assessing the expression of neural progenitor markers SOX2 and NESTIN. **(E)** Genome browser tracks at the *ZNF638* locus showing bulk RNA sequencing and H3K4me3 with CUT&RUN in *ZNF638* CRISPRi and non-targeting control. Each RNA sequencing tracks shown are overlaid three independent replicates (n=3) of each cell line. Bars for RT-qPCR are the mean of three technical replicates and error bars show the standard error of the mean. Statistical significance was determined with 2^−ΔΔCt^ values using one-way ANOVA and Dunnett’s multiple comparison test. CRISPRi experiments have been performed at least three times in two hNPC lines, with similar results.

### ZNF638 is an adaptor for HUSH-MORC2-dependent heterochromatin at passenger L1s

Previous studies identified that binding of short cytidine-rich dsDNA clusters (CCCCC/G) by ZNF638 is responsible for HUSH recruitment at unintegrated retroviral sequences in infection models, leading to SETDB1-dependent H3K9me3 heterochromatin formation.^24^ We first explored the interaction of ZNF638 with the HUSH-MORC2 corepressor in hNPCs and its putative role in heterochromatin maintenance. Using hNPCs expressing HA-tagged ZNF638 we could readily co-immunoprecipitate (co-IP) HUSH subunit MPP8 and H3K9me3-marked chromatin (**Figure 4A**). CUT&RUN sequencing for H3K9me3 in ZNF638 CRISPRi hNPCs revealed a loss of this heterochromatin mark over hundreds of sites relative to controls (**Figure 4B**), with a particular depletion at L1 retroelements. Strikingly, the large majority of targets (using size cutoffs 1 kb, or 6 kb to capture full-length retroelements) were intronic and in sense with the host gene, *i.e.*, passenger retroelements, despite these elements being less abundant genome-wide. The particular enrichment for ZNF638-dependent H3K9me3 over passenger L1s mirrored our previous observations of HUSH-MORC2-dependent H3K9me3 in the same hNPC line (**Figure 4C,D**).^20^ Apart from the enrichment for passenger L1s, we further identified that L1s losing H3K9me3 in ZNF638 CRISPRi hNPCs were longer and contained a greater number of cytidine cluster motifs than randomly-subsampled sets of non-targeted L1s, with an enrichment at the 5’ UTR of full-length elements, *i.e.* the position of the L1 promoter (**Figure 4E**). Cytidine clusters in targeted elements were typically but not always found on the sense strand of L1s, but we noted the presence of additional clusters on the antisense strand towards the 3’ end.

**Figure 4.**
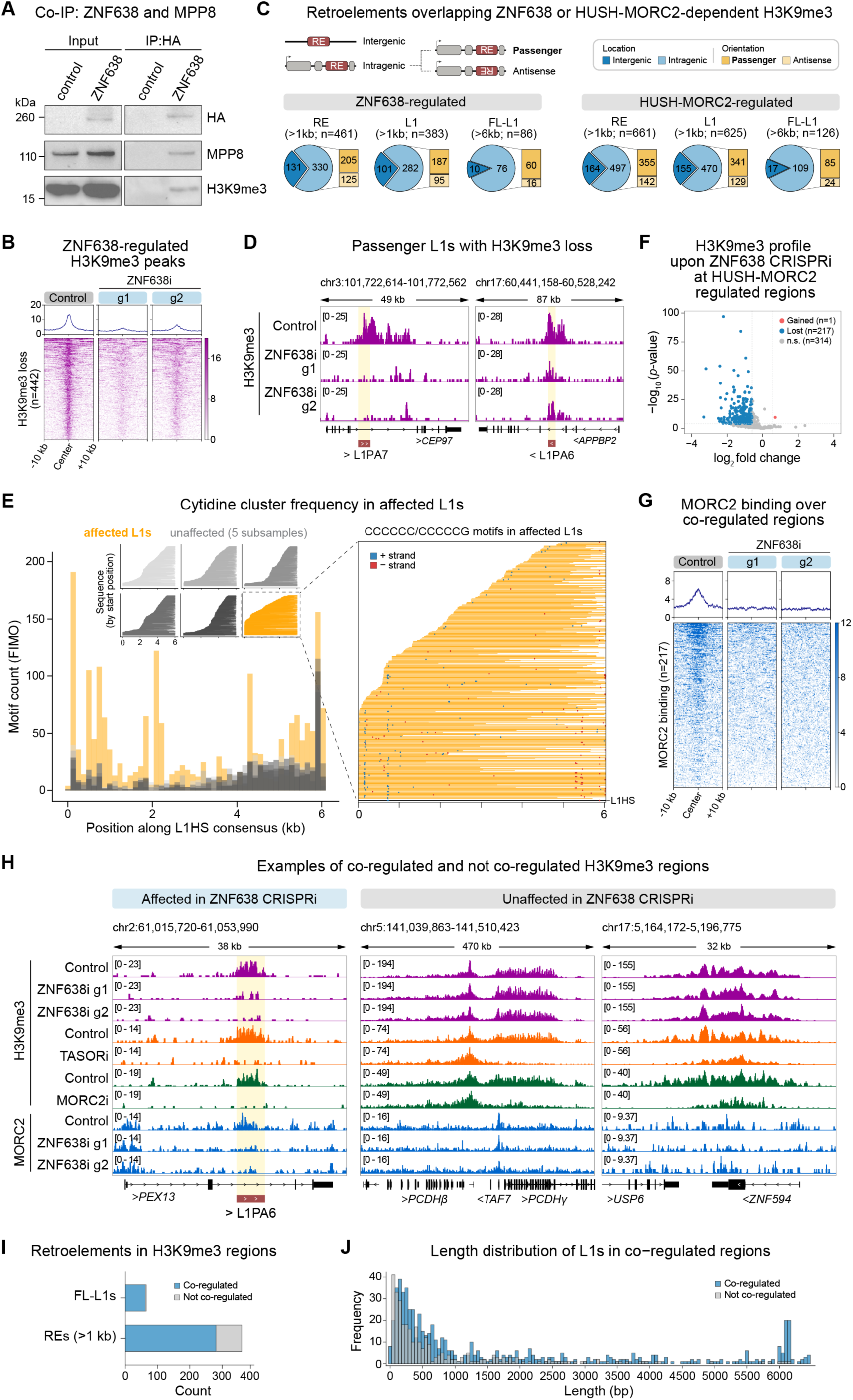
ZNF638 acts as a HUSH-MORC2 adaptor at passenger L1s. **(A)** Co-immunoprecipitation (Co-IP) assay of ZNF638 and MPP8 in nuclear lysates extracted from ZNF638 CRISPRi hNPCs expressing HA-tagged ZNF638 or empty vector as control. Results are representative of two independent experiments. **(B)** Heatmaps showing H3K9me3 CUT&RUN signal in ZNF638 CRISPRi and control hNPCs, plotted over region losing H3K9me3 in ZNF638 CRISPRi. Displayed are the genomic regions 10 kb upstream and downstream from the peak centre. **(C)** Schematic representation of genomic location of retroelements (REs) and L1s overlapping regions losing H3K9me3 in ZNF638 CRISPRi hNPCs (left) or HUSH-MORC2 CRISPRi hNPCs (right, based on data from Pandiloski et al. 2024), demonstrating an enrichment for passenger L1s in both cases. **(D)** Genome browser tracks showing examples of passenger L1s with loss of H3K9me3 upon ZNF638 depletion. **(E)** Cytidine cluster distribution over affected (n=384) and five subsamples of unaffected L1s (n=384), using FIMO motif detection from the MEME Suite. Sequences were aligned against the L1HS consensus and the motifs were plotted. The zoomed window over affected L1s details the position of the motifs, reporting both positive- and negative-strand motifs, strictly for CCCCCS motifs. **(F)** Volcano plot showing H3K9me3 changes over published HUSH-MORC2-regulated regions (Pandiloski et al. 2024) in ZNF638 CRISPRi hNPCs compared to non-targeting control. Significance was determined by | fold change | >1.5 and *p* < 0.0001. For details see Methods. **(G)** Heatmaps showing MORC2 CUT&RUN enrichment over 217 HUSH-MORC2-ZNF638 co-regulated H3K9me3 regions, spanning genomic regions 10 kb upstream and downstream of the peak centre. **(H)** Genome browser tracks showing examples of genomic regions regulated by HUSH-MORC2-dependent H3K9me3 that were affected (passenger L1s, left) and unaffected (genic targets, right) by ZNF638 depletion. **(I)** Number of retroelement and FL-L1 overlaps in HUSH-MORC2-ZNF638 co-regulated H3K9me3 regions compared with not co-regulated (*i.e.* sensitive to HUSH-MORC2 but not ZNF638). (**J**) Length distribution of L1s overlapping co-regulated and not co-regulated H3K9me3 regions.

We further explored the idea that ZNF638 is necessary for H3K9me3 maintenance at the same regions as those regulated by HUSH-MORC2. We observed that 40% (217/532) of H3K9me3 regions controlled by HUSH-MORC2 also lost H3K9me3 upon *ZNF638* CRISPRi (fold change < −1.5; *p* < 0.0001), with more regions trending in the same direction but falling short of the cutoff (**Figure 4F**). The loss of MORC2 chromatin binding – a signature of HUSH-dependent heterochromatin – over the co-regulated regions supported these observations (**Figure 4G**). H3K9me3 regions co-regulated by HUSH-MORC2 and ZNF638 contained a significantly higher overlap with retroelements (n=282, mean length 3.6 kb) than those sensitive to HUSH-MORC2 only (n=80, mean length 2.4 kb), which correlated with the enrichment of full-length (>6 kb) passenger L1s in the co-regulated regions (**Figure 4H,I,J**). Notably, H3K9me3 levels at other genic (non-retroelement) HUSH-MORC2 targets, such as the clustered protocadherins (cPCDH) and ZNF 3’ exons, were unaffected by the *ZNF638* depletion (**Figure 4H**). Taken together, our findings suggest that ZNF638 acts as a specific adapter for the HUSH-MORC2 pathway to reinforce H3K9me3 formation at long or full-length passenger L1s.

### ZNF638 protects against cryptic misprocessing of passenger retroelements

We next queried the functional consequences of *ZNF638* loss on the hNPC transcriptome. We performed paired-end (2 x 150 bp), polyA-selected bulk RNA-seq on *ZNF638* CRISPRi hNPCs and controls, including a reduced fragmentation step to optimize for analysis of repeats such as retroelements. Both unique mapping and multi-mapping approaches were used to measure gene and retroelement mRNA at individual and subfamily resolution (**Figure 5A, Supplementary Fig. 4A**). The loss of *ZNF638* caused significant upregulation of hundreds of retroelements including L1s, processed pseudogenes and retrogenes (**Figure 5B**). We also observed widespread transcriptional deregulation at LTR-containing ERVs such as composite Harlequin and mammalian LTR (MLT) elements, corroborated by subfamily-level analysis with TEtranscripts^48^ (**Supplementary Fig. 4A,B**). As observed in the heterochromatin profiling experiments, affected sequences were primarily passenger retroelements, *i.e.*, on the same strand as the host gene (**Figure 5C,D**). Interestingly, we observed only occasional overlap between those elements exhibiting transcriptional changes and those losing the heterochromatin H3K9me3 mark, suggesting that the genic context and sequence of the retroelement, rather than chromatin state alone, governs susceptibility to transcriptional deregulation (**Supplementary Fig. 5A,B**).

**Figure 5.**
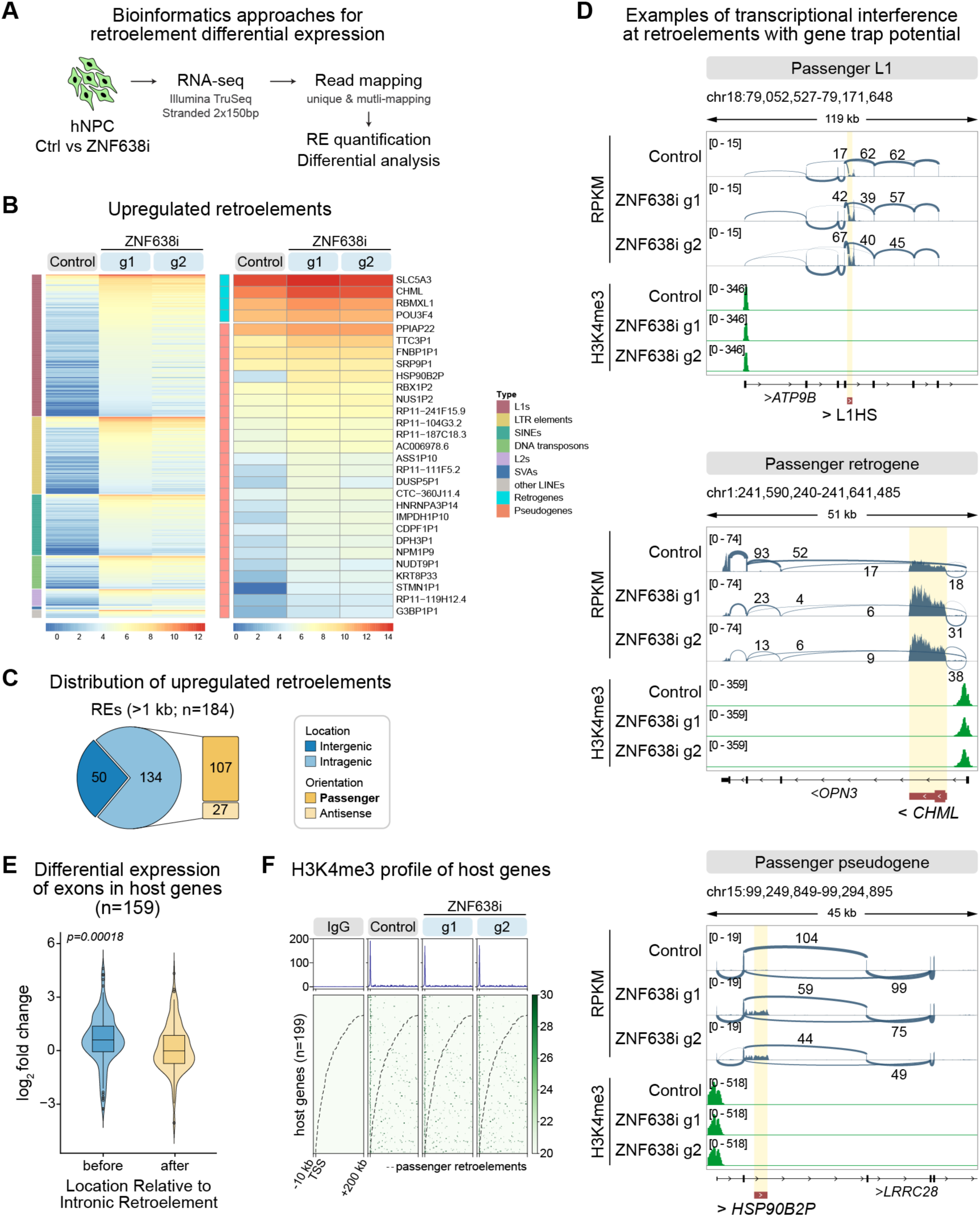
ZNF638 protects against cryptic misprocessing of passenger retroelements. **(A)** Schematic of bioinformatic workflow using unique and multi-mapping approaches following bulk RNA sequencing (RNA-seq) of hNPCs to quantify retroelement (RE) expression. **(B)** Scaled heatmaps showing normalised counts of differentially upregulated individual REs (LFC>2, *p*adj<0.05), retrogenes and pseudogenes (LFC>0, *p*adj<0.05) in ZNF638 CRISPRi hNPCs. Data from the two gRNAs was pooled to account for potential off target effects from one of the gRNAs. **(C)** Pie charts showing the number of passenger retroelements differentially upregulated in ZNF638 CRISPRi hNPCs, filtered based on length >1 kb and characterised based on genomic location and orientation of intragenic retroelements with reference to host genes: sense (passenger) and antisense. **(D)** Sashimi plots (top) showing differential exon and splice junction usage and genome browser tracks (bottom) showing H3K4me3 CUT&RUN signal between ZNF638 CRISPRi and control hNPCs, over genes containing passenger retroelements. **(E)** Violin plot showing the expression of the first exon expressed upstream (before) and downstream (after) of passenger retroelements. Box plots indicate the median (central line) and interquartile range (IQR; box boundaries) with whiskers extending +1.5 IQR from first and third quartiles. Statistical significance was assessed by two-sided Wilcoxon rank-sum test with continuity correction. **(F)** Heatmaps showing H3K4me3 CUT&RUN enrichment over genes and the dotted lines represent the end of each passenger retroelement. Displayed are the genomic regions spanning 10 kb upstream of the gene transcription start site (TSS) to 200 kb downstream of TSS.

The presence of passenger retroelements has the potential to interfere with host gene transcription *via* cryptic splicing and termination signals, leading to gene trapping (**Figure 1C**). In line with this, we observed numerous instances where passenger retroelements were included in genic transcripts in hNPCs, with exacerbation of this transcriptional interference in the absence of ZNF638. Analysis of junction reads supported retroelement-dependent splicing changes, intron retention and premature termination in *ZNF638* CRISPRi hNPCs (**Figure 5D**). In most cases we observed increased termination at the 3’ end of the passenger retroelement, albeit our polyA-enriched libraries selected for these signals. For example, transcripts corresponding to, and terminating within, the *CHML* retrogene were significantly upregulated upon *ZNF638* CRISPRi (LFC 1.3, *p*<1e-22). The effects on *CHML,* which sits as a passenger retroelement in the first intron of *OPN3,* were accompanied by a major loss of downstream *OPN3* expression (LFC −2.6, *p*<1e-22). This interference was recapitulated to varying extent at more than a hundred genes, resulting in a significant loss of signal from exons downstream of ZNF638-controlled passenger retroelements relative to those upstream (**Figure 5E**). Importantly, in all cases the activity of host gene promoters appeared largely unaffected upon *ZNF638* depletion, as assessed by levels of the H3K4me3 active mark at the TSS (**Figure 5D,F**). We confirmed these observations by repeating CRISPRi experiments in a second hNPC line with a different genetic background (**Supplementary Fig. 6**).

Together our results suggest that ZNF638 plays a critical functional role in the co/post-transcriptional regulation of passenger retroelements, to protect host genes from gene trapping *via* aberrant misprocessing of these intronic sequences.

### The RS domain of ZNF638 is required for the transcriptional control of passenger retroelements

Our data so far point to two functions of ZNF638 at passenger retroelements: as an adapter for HUSH-MORC2-dependent heterochromatin at full-length passenger L1s, and as a protective factor against cryptic termination or misprocessing at passenger retroelements more widely. We next sought to dissect these functions by systematically removing annotated ZNF638 domains associated with putative DNA- and RNA-binding activities. We re-introduced HA-tagged ZNF638 and domain deletion mutants to *ZNF638* CRISPRi hNPCs (**Figure 6A**) at MOI 1, confirming that all mutants recovered ZNF638 expression as assessed by RT-qPCR (**Figure 6B**), Western blotting (**Figure 6C**) and imaging (**Figure 6D**). We further verified that nuclear localization was not grossly perturbed in immunocytochemistry experiments with and without a cytoplasmic pre-extraction step, where the loss of soluble GFP (genetically encoded in the CRISPRi vector) acted as a positive internal control (**Supplementary Fig. 7A,B**). To determine which domains are responsible for the transcriptional regulatory function of ZNF638, we leveraged the large effect size on *OPN3* expression (containing the passenger *CHML* retrogene) upon *ZNF638* CRISPRi as a convenient readout of ZNF638 function using RT-qPCR. Expression of HA-tagged ZNF638 robustly rescued *OPN3* expression relative to the empty vector control. Notably, the three tandem RRMs were dispensable for this function. Data for constructs lacking the DB or ZF domain were consistent with partial rescue, whereas relative *OPN3* expression in cells containing the RS-deletion mutant (ΔRS) was indistinguishable from the empty vector control (**Figure 6E**).

**Figure 6.**
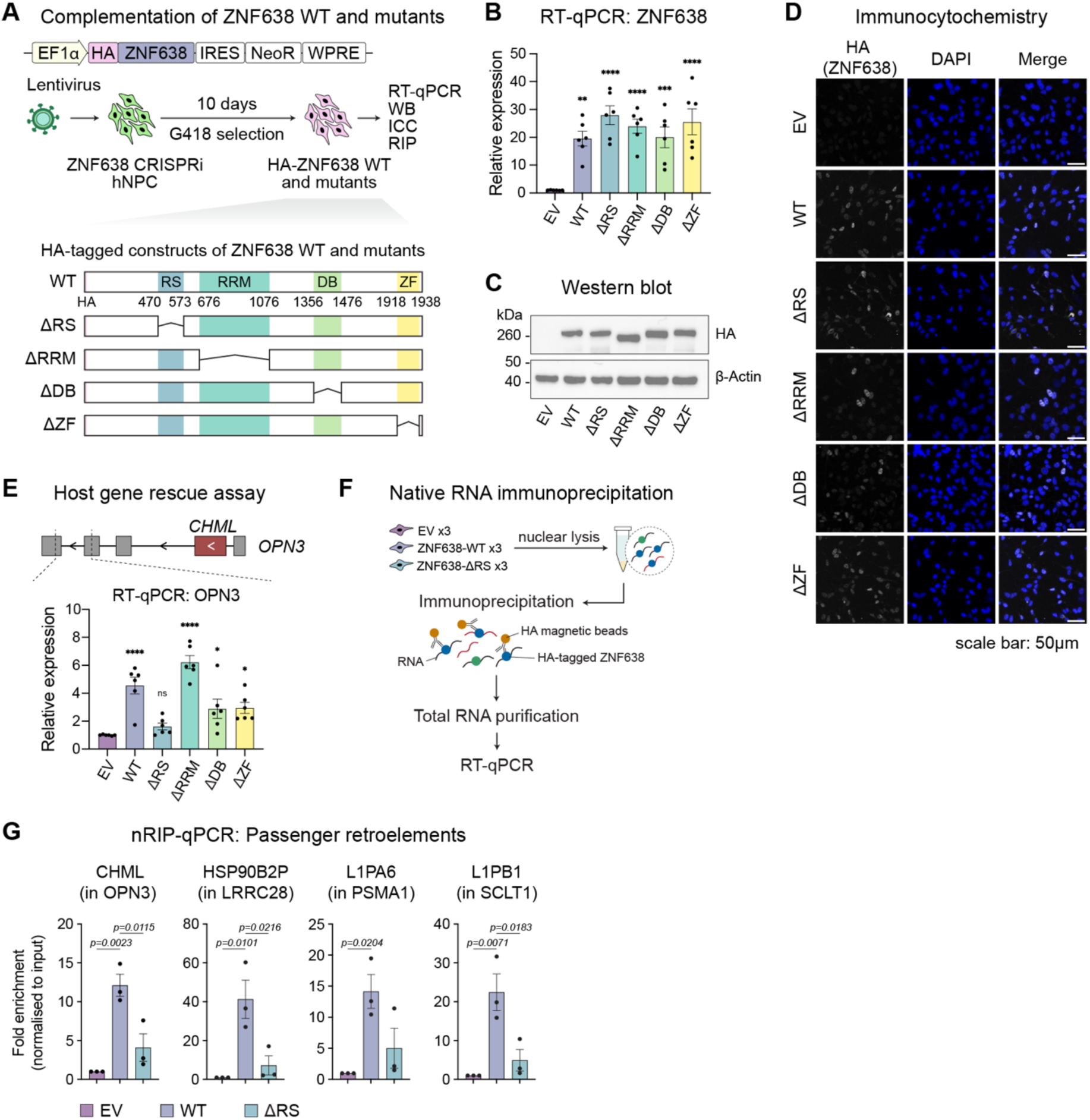
RNA binding by the RS domain of ZNF638 is essential for the transcriptional control of passenger retroelements. **(A)** Schematic workflow of complementation experiments with lentiviral vectors carrying HA-tagged ZNF638 full-length wildtype and domain deletion mutants in ZNF638 CRISPRi hNPCs, with G418 antibiotic selection for 10 days and subsequent analyses (top). Schematic representation of N-terminal HA-tagged construct of wildtype ZNF638 and individual domain deletion mutants, with start and end amino acid residues for each domain based on Uniprot Q14966 (bottom). **(B)** Validation of ZNF638 mRNA expression level with RT-qPCR in complemented hNPC lines. **(C)** Protein expression with Western blot, in complemented HA-tagged ZNF638 and mutants compared to empty vector (EV) control. **(D)** Immunocytochemistry of complemented hNPCs assessing the expression of ZNF638 with anti-HA antibody. **(E)** Rescue experiment using RT-qPCR quantifying expression of OPN3 exons downstream of ZNF638-targeted retroelement CHML in HA-tagged ZNF638 and mutants. Bars for RT-qPCR (**B** and **E**) are the mean of six cDNA replicates (n=6) from three independent experiments, with error bars showing the standard error of the mean. Statistical significance was determined using one-way ANOVA and Dunnett’s multiple comparison test. (\**p*<0.05; \*\**p*<0.01; \*\*\**p*<0.001; \*\*\*\**p*<0.0001; ns: not significant). **(F)** Schematic workflow of native RNA immunoprecipitation (nRIP) of HA-tagged hNPCs using anti-HA magnetic beads. **(G)** nRIP-qPCR showing fold enrichment of target passenger retroelements. Bars for nRIP-qPCR are the mean of three independent experiments (n=3), normalised to input, with error bars showing the standard error mean. Statistical significance was determined using one-way ANOVA and Tukey’s multiple comparison test.

These data suggest that the RS domain of ZNF638 is critical for the control of passenger retroelements. The RS domain is a low complexity sequence typically found in the SR family of splicing proteins, where it engages in protein-protein and protein-RNA interactions. We therefore sought to determine the RNA-binding capacity of ZNF638 at passenger retroelements and its putative dependence on the RS domain, using native RNA immunoprecipitation (nRIP) experiments (**Figure 6F**). The nRIP-qPCR analysis revealed an enrichment of several deregulated retroelement RNAs in immunoprecipitates of WT HA-ZNF638 with significant depletion in the absence of the RS domain (**Figure 6G**). Together these data are consistent with the model that ZNF638 associates with passenger retroelements to protect against transcriptional interference at these sequences, and that this this function depends on its low complexity RS domain.

### ZNF638 associates broadly with retroelement RNA transcribed on the sense strand

To assess the specificity and extent of the association of ZNF638 with retroelement RNA genome-wide, we subjected total RNA from RIP experiments to Illumina sequencing (RIP-seq). We sequenced two independent replicates (*i.e.*, independent cell culture and independent IPs) for both WT and ΔRS samples, and calculated enrichment of each variant compared to empty vector (EV) controls (**Figure 7A**). Specific immunoprecipitation of both protein variants was confirmed by HA-immunoblotting (**Figure 7B**) – here we noted a more efficient precipitation of the ΔRS mutant despite equal protein input in both replicates. Differential enrichment analysis with stringent cutoffs of log-fold enrichment (>2) and retroelement length (>1 kb) identified a remarkable abundance of retroelement RNA of all classes enriched in WT vs EV and WT vs ΔRS comparisons (**Figure 7C**). In line with RIP-qPCR results, we found that the majority of ZNF638 association with retroelement RNA was dependent on its RS domain, including those elements identified at upregulated in RNA-seq experiments (**Supplementary Fig. 8A,B**). Some elements remained bound to the ΔRS variant, perhaps suggestive of activity among other ZNF638 domains (e.g. RRMs) that we did not further investigate here. Among ZNF638-associated retroelements we identified a particularly striking association with L1s including younger, primate-specific (L1P) and older mammalian (L1M) subfamilies (**Figure 7D, E**), of which more than 90% were intronic sequences. Here it is important to emphasize that L1Ms are shorter on average than L1Ps, and we also observed widespread association of ZNF638 with extensively-truncated (<1 kb) L1 fragments, where L1Ms are overrepresented. Most strikingly, intronic retroelements associated with ZNF638 were enriched on the same strand as the host gene *i.e.* passenger retroelements (**Figure 7E-G**). This included a number of long genes with documented relevant to neural health and disease including *KCNT2* (encoding a potassium channel subunit, with links to a developmental and epileptic encephalopathy), *SNCA* (encoding alpha-synuclein, a protein involved in vesicular trafficking with broad associations to neurodegenerative disease) and *MAPK10* (encoding JNK3, a nervous system kinase that regulates synaptic plasticity) (**Figure 7F, Supplementary Fig. 8C**). While we caveat here that we did not necessarily observe transcriptional or epigenetic deregulation at all bound introns in the absence of ZNF638, these results are consistent with ZNF638 acting as a central RNA-binding hub at intronic retroelements transcribed on the sense strand, a likely critical function in diverse biological contexts. We conclude that ZNF638 binds broadly to passenger retroelements, protecting long neural genes in two distinct modes: first by promoting heterochromatin formation at full-length L1s *via* the HUSH-MORC2-H3K9me3 axis, and second, by restricting transcriptional interference at elements with gene trapping potential *via* its low complexity RNA-binding domain (**Figure 7H**).

**Figure 7.**
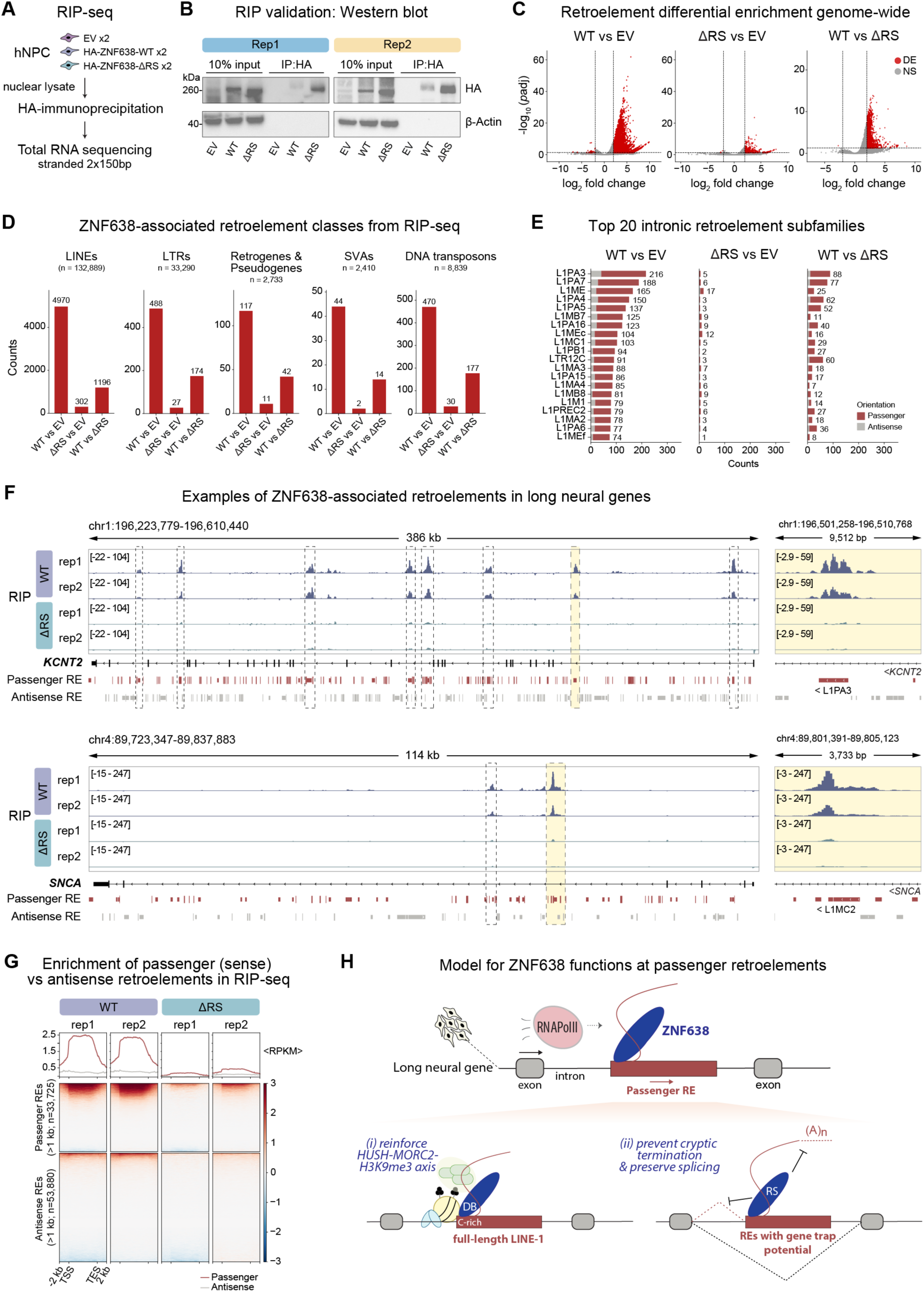
ZNF638 associates broadly with retroelement RNA transcribed on the sense strand. **(A)** Schematic of HA-ZNF638 RNA immunoprecipitation with sequencing (RIP-seq) experiment. EV, empty vector control. **(B)** Validation of HA-ZNF638 RIP by immunoblotting for each experimental replicate. **(C)** Differential enrichment analysis (DESeq2) of individual retroelements retrieved from RepeatMasker for the given comparisons, enriched elements are highlighted in red (log2FoldChange >2, padj <0.05). Unique mapping was enforced and elements were filtered for size (>1 kb). **(D)** Elements (>1 kb) from differential enrichment analysis for each comparison belonging to the given retroelement classes. DNA transposons are also shown. **(E)** The number of differentially-enriched intronic elements belonging to the top 20 subfamilies in the WT vs EV comparison, together with their orientation relative to the the host gene. **(F)** Genome browser examples of HA-ZNF638 RIP-seq signal at long neural genes *KCNT2* and *SNCA*. Displayed are the arithmetic difference of RPKM-normalized signal relative to empty vector controls for each experiment. Also shown are intronic retroelement annotations (passenger/sense shown in red; antisense shown in grey). Note that both genes on the – DNA strand. **(G)** Heatmap of HA-ZNF638 RIP-seq signal for all intronic retroelements >1 kb divided by sense (passenger, red) and antisense (grey) orientations relative to the host gene. **(H)** Model for ZNF638 functions at passenger retroelements.

## Discussion

In this study we identify ZNF638 as a central regulator of passenger retroelements, that is, intronic retroelements on the same strand as a transcribed host gene. ZNF638 binds broadly to retroelement RNA on the sense strand, reinforcing HUSH-MORC2-dependent heterochromatin at full-length passenger L1s, and protecting against cryptic transcriptional interference at passenger retroelements. We noted limited concordance between H3K9me3 changes and transcriptional deregulation at passenger retroelements, which we speculate reflects the relative strength of splicing and termination signals at targeted retroelements, and emphasizes that chromatin state alone is insufficient to drive transcriptional interference. Nevertheless, these mechanisms provide a framework for understanding how mammalian genomes accommodate such a large retroelement occupancy within introns of actively transcribed genes. Retroelements including L1s, ERVs and processed pseudogenes are important sources of regulatory innovation over evolutionary timescales, but their promoters, splicing and termination signals also pose challenges to host gene expression. We consider that this tension may be of particular relevance in the nervous system, where high transcript diversity and long neural genes is a feature of organ and organism-level complexity. ZNF638 binding and ZNF638-dependent activities at passenger retroelements, and high conservation of the protein particularly in mammals, are consistent with the idea that this factor is central in buffering the deleterious consequences of retroelement accumulation in complex vertebrate gene architectures.

The functional dependence of HUSH on ZNF638 for heterochromatinization at passenger L1s suggests an extension of the canonical HUSH model, at least in differentiated cells such as NPCs. In the prevailing model, which has mostly been worked out using transgene reporters, HUSH recruitment to L1s is initiated by binding of nascent A-rich intronless transcripts by Periphilin.^18,19^ In contrast, ZNF638 has been implicated in a non-canonical, DNA-dependent mode of HUSH recruitment through binding to cytidine clusters in LTRs of exogenous viral genomes.^24,26^ Our data at endogenous retroelements are consistent with a model where DNA and, likely, RNA binding by ZNF638 contributes to HUSH-dependent H3K9me3 deposition and MORC2 recruitment at intact elements enriched for cytidine clusters around the L1 promoter region. We speculate that such a model reinforces heterochromatinization at the promoter of those most potentially deleterious full-length L1s; indeed, a cytidine-rich promoter directly adjacent to an A-rich transcript is a particular feature of transcriptionally active viral and non-viral retroelements. Interestingly, ZNF638 appears to be a specific HUSH accessory at retroelement sequences: we detected no major epigenetic or transcriptional deregulation of genic HUSH targets in hNPCs such as clustered protocadherin and ZNF genes, though this requires further investigation. Activity of ZNF638 transcriptional regulation also extended to other retroelement families, most notably endogenous retroviral elements and retrogenes, and unlike HUSH, we observed widespread binding to short L1 fragments in RIP-seq experiments. These observations may explain why ZNF638, as a non-constitutive accessory of HUSH, was not detected in genetic screens that originally identified the complex.^13–15^ That HUSH-targeted genes also contain cytidine clusters, which is a highly abundant and flexible genomic feature at many regulatory elements, emphasizes that the recognition of retroelements by ZNF638 DNA- and RNA-binding domains likely requires multiple signals.

Whether ZNF638 binding of retroelement RNA is sufficient for its function in protecting host genes from transcriptional interference remains to be determined, but the dependence of this activity on the low complexity RS domain supports a model in which ZNF638 can act directly at nascent retroelement-containing transcripts. RS domains typically bind to both RNA and proteins in a non-sequence-specific manner that may be controlled by phosphorylation, leading to changes in pre-mRNA splicing.^49,50^ However, whether and how ZNF638 may recruit or compete with the splicing machinery and other RNA-binding proteins including Periphilin, at passenger retroelements, is an important question. The protective mechanism identified in hNPCs mirrors the “intronization” of L1s mediated by SAFB proteins in human and mouse cell lines.^6^ Notably, ZNF638 co-immunoprecipitated with SAFB1, a DNA- and RNA-binding protein that is enriched at A-rich, methylated L1 sense RNA.^6^ This raises the possibility that ZNF638 is a bridge between SAFB proteins and HUSH in retroelement control.

Our data also motivate investigation of ZNF638 function across a developmental time course. We recently showed that the intact promoters of evolutionarily-young, active L1s are transcriptionally silenced by MORC2-directed CpG methylation established in pluripotent cells.^21^ These L1s, which we distinguish as ‘driver L1s’, may sit within or outside genes. Though the distinction between these driver and passenger L1s is a fundamental one, it is widely overlooked in mechanistic studies of L1 regulation and transcription, which often treat L1s as a family of interspersed repeats *en masse*. How these different elements are controlled is essential to understand, not least given the growing interest in mechanisms of L1 and retroelement-induced immune signalling, and the potential role of chromatin regulators in gatekeeping these pathways.^51^ For example, the newly described HUSH2 complex offers a mechanistic explanation for coupling of retroelement silencing to an immune response: in this model, HUSH2 represses interferon-stimulated genes such that under conditions of retroelement activity, HUSH sequesters shared protein subunits MPP8 and Periphilin, leading to loss of HUSH2 repression and concomitant innate immune stimulation.^27,28^ Whether and how ZNF638-dependent recruitment of HUSH-MORC2 at passenger L1s figures in this equilibrium is interesting: in particular, how does the host discriminate between transcription of passenger L1s (as part of genic pre-mRNA) and the more threatening activity of young, driver L1s?

Finally, the recurring genetic association between *ZNF638* and neurological phenotypes suggest that our molecular observations likely play an important role in human health. The locus is under strong constraint against loss of function variants, and GWAS variants, including one linked to MS severity, are associated with the *ZNF638* expression.^31,52^ Intriguingly, the human *ZNF638* gene itself contains recent retroelement integrants with regulatory potential, highlighting again how the accumulation of retroelements and the emergence of silencing mechanisms are intertwined features of vertebrate evolution.^2^ In terms of specific neurological disorders, whether variation in *ZNF638* expression may be relevant for the pathology of MS is unclear but of interest, given its documented roles in repressing both exogenous and, now, endogenous viral elements. More broadly, retroelement deregulation, intron retention and other RNA processing defects are common features of many neurodegenerative disorders.^9^ Analysis of ZNF638 function in other cell types including post-mitotic cells of the human nervous system, and how variation at *ZNF638* affects retroelement regulation and RNA processing in these contexts, warrants further research.

## Methods

### Cell culture

Human neural progenitor SAI2 cell line was derived from hindbrain of male embryo at Carnegie stage 16.^47^ Key findings were corroborated in a second iPSC-derived NPC line CTRL7.^53^ Both lines have the characteristics of neuroepithelial-like stem cells and were cultured according to the standard protocol.^54^ Briefly, cells are cultured on flasks and multiwell plates pre-coated with poly-L-ornithine hydrobromide (30 mins at 37 °C, 15 µg/mL, Sigma, #P3655) and mouse laminin (4 h at 37°C, 2 µg/mL, Sigma, #L2020) diluted in Ca^2+^ and Mg^2+^-free DPBS (-/-, Gibco, #14190-144), and maintained in DMEM/F-12 (Gibco, #21331-020) supplemented with L-glutamine (1x, Gibco, #25030-081), Penicillin/Streptomycin (1x, Gibco, #15140-122), N2 (1x, Gibco, #17502-048), B27 (0.05x, Gibco, #12587-010), EGF (10 ng/mL, Gibco, #PHG0313) and bFGF (10 mg/mL, Gibco, #PHG0021). Medium was changed daily and cells were passaged at 1:3 ratio every 2-3 days with TrypLE Express (Gibco, #12605-010) and Defined Trypsin Inhibitor (Cascade Biologics, #R-007-100). The media was supplemented with ROCK inhibitor Y27632 (10 µM, Miltenyi, #130-103-922) following cell thawing, passaging, lentivirus transduction and fluorescence-activated cell sorting (FACS). Cells were routinely tested for mycoplasma and returned a negative test.

### Lentiviral production (third generation)

Lentiviral vectors were produced according to previously described standard protocol.^55^ Briefly, 80% confluent HEK293T cells were co-transfected with three packaging plasmids (pMD2G, pMDL, and psRev), approximately 30 µg of DNA, and polyethyleneimine (PEI 25 kDa, Polysciences) in DPBS (-/-). Culture media containing lentiviral particles 48 h post-transfection were centrifuged (800 x g, 10 mins, 4°C) and filtered through 0.45 µm to remove debris. Lentiviral particles were harvested by centrifugation (25,000 rpm for 90 mins, at 4°C) and the pellets resuspended in cold DPBS and incubated overnight at 4°C. Aliquots of lentiviral particles were stored at −80°C until further use. Titration was determined by RT-qPCR targeting the viral WPRE sequence and compared to a reference virus of known titre. Titres ranged between 10^8^-10^9^ TU/mL were used for transduction.

### CRISPR interference (CRISPRi)

The protocol was performed as described previously.^56^ To inhibit the transcription of ZNF638, gRNAs were designed in proximity of the transcription start site of the gene (**Table 1**). The annealed oligos were cloned at BsmBI site into a dCas9-KRAB-T2a-GFP lentiviral backbone, containing U6 promoter to drive the gRNA expression and Ubiquitin C promoter to drive dCas9-KRAB-T2a-GFP expression (pLV hU6-sgRNA hUbC-dCas9-KRAB-T2a-GFP, a gift from Charles Gersbach, Addgene plasmid #71237).^57^ A control lentiviral vector containing gRNA sequence absent from the human genome (*lacZ*) was used as a non-targeting control. hNPCs were transduced with the lentiviruses at multiplicity of infection (MOI) 5 and GFP-positive cells were sorted with FACS (FACSAria III, BD Biosciences) on day 10 at 4°C. Sorted cells were centrifuged at 400 x g for 10 mins and pellets were snap frozen on dry ice and stored at −80°C for downstream analyses or maintained GFP-sorted cells in culture.

**Table 1.**
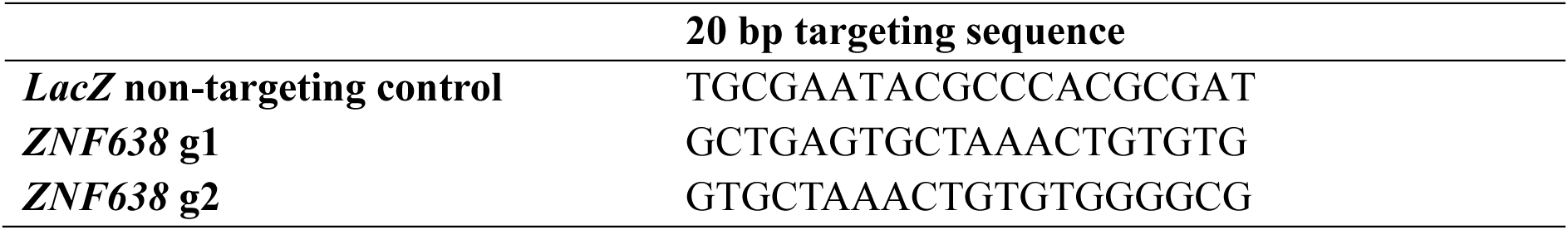
Guide RNA sequences for CRISPRi approach.

### Lentiviral expression of HA-ZNF638 variants (second generation)

For the expression of full-length ZNF638 WT and mutants on ZNF638 CRISPRi background, lentiviral constructs carrying ZNF638 domain deletion mutations with N-terminal HA-tag were generated from the plasmid pLVX-EF1α-IRES-Neo-HA-NP220, kindly provided by Dr. Stephen P. Goff (Columbia University, USA), using selective digestion and PCR amplifications to specifically delete the RS, RRM, DB, or ZF regions by site-directed mutagenesis using Q5® Site-Directed Mutagenesis Kit (NEB, #E0554S) according to the manufacturer’s protocol and outward-facing primers flanking the target sequences. Amplified products were phosphorylated, ligated and transformed into One Shot Stbl3 Chemically Competent *E. coli* (Invitrogen, #C737303). All constructs were verified by gel visualisation (1% agarose) after BamHI (Fermentas) restriction enzyme digestion and Nanopore sequencing (Eurofins genomics). Lentiviral particles were produced using HEK293T cells co-transfected with two packaging plasmids (pMD2G, and pBR8.91) and PEI in DPBS (-/-). The subsequent steps are the same as above with titres determined by RT-qPCR. Titres ranged between 10^8^-10^9^ TU/mL were used for transduction. ZNF638 CRISPRi cells were then transduced with the mutant lentiviral constructs at MOI 1. At 48 h post-transduction, cells expressing HA-tagged full-length ZNF638 WT and mutants were selected and maintained in culture medium supplemented with 0.2 mg/mL Geneticin (G418 Sulfate, Gibco, #10131-035) for downstream analyses.

### Intronic retroelement occupancy analysis

Intronic coordinates were defined using a custom Simplified Annotation Format (SAF), generated from intron annotations obtained from the UCSC Genome Browser (GRCh38/hg38). Redundant isoforms were filtered using AWK, keeping only the longest isoform per gene, to avoid overestimation of intronic space due to redundancy in transcript presence. Total intronic sequence was defined as the sum of all retained intron lengths in base pairs and used as the base for all occupancy calculations. Retroelement and repeat annotations were obtained from RepeatMasker for hg38 in GTF-format. Repeat element names were extracted from the gene_id attribute field of each GTF entry using regex parsing in R (v4.6.1). Elements were classified into five classes based on their prefixes: LINEs (L1, L2, L3, L4, CR1, RTE, Penelope, HAL1, Tx1, MamRTE, MamTip); SINEs (Alu, B1, B2, B4, ID, MIR, FLAM, FRAM, MamSINE); SVAs (SVA); LTR elements (LTR, ERV, HERV, MaLR, THE, MST, MLT, HERV subfamilies including HERVK, HERVL, HERVH, HERVI, and internal fragments denoted by -int or _int suffixes); DNA transposons (Charlie, Tigger, MER, hAT, TcMar, Mariner, Harbinger, Helitron, Crypton, PiggyBac, Kolobok, EnSpm, CMC, Zator, Sola, MULE, MADE, OldhAT). Simple repeats, satellites, low-complexity regions, and tandem repeat elements (identified by prefixes or suffixes such as -rich, Simple, Low, Satellite, sat, SAT) were excluded from all downstream analyses. Elements that do not match any category were flagged as CHECK, controlled manually and excluded afterwards. Pseudogenes (gene_type = processed_pseudogenes) and retrogenes (tag = retrogene) were extracted separately from the GENCODE v38 GTF at the gene level, to avoid double-counting across isoforms, and treated as a distinct class in all analyses. All genomic interval operations were performed in R using the GenomicRanges package (v1.64) from Bioconductor (v3.23). Retroelement entries and pseudogene and retrogene loci were converted to GRanges objects and intersected with the intron intervals using findOverlaps(). Sense (‘passenger’) elements were defined as those overlapping with an intron on the same strand as the host gene (‘ignore.strand = FALSE’). Antisense elements were identified by first performing a strand-agnostic intersection (‘ignore.strand = TRUE’) and retaining only hits where the retroelement and intron strand were discordant. The overlapped base pairs were calculated by intersecting element coordinates with intron boundaries (overlap_start = max(‘element_start, intron_start’), overlap_end = min(‘element_end, intron_end’)). Through this approach, only the intronic portion was considered, while elements extending beyond intron boundaries were not excluded. Occupancy per class was expressed as total overlapping base pairs as percentage of total intronic sequence. Data manipulation and visualisation were performed using dplyr (v1.2.1) and ggplot2 (v4.0.3), respectively.

### Characterisation of intronic retroelements in neural genes

To investigate whether genes preferentially expressed in the brain (‘brain-enriched’) carry a higher number of retroelements in their introns, a comparative analysis was performed between brain-enriched genes (n=2,201), and all other human genes (n=35,826). Total intronic length was obtained by submitting the brain-enriched and “other genes” GTF files to GENCODE Regions (https://github.com/saketkc/gencode_regions). The resulting intron BED files were processed in RStudio (v4.6.0), where total intronic length was computed per Ensembl ID and log10-transformed for each dataset. Statistical analysis was performed using the Wilcoxon rank-sum test. Brain-enriched genes were defined as genes with elevated expression in brain tissues, as classified by the Human Protein Atlas (proteinatlas.org). Gene size comparison was performed using gene coordinates retrieved from Ensembl *via* biomaRt (v2.68.0). Gene size was defined as the genomic distance between annotated start and end positions converted to kilobases (kb). Groups were compared using a two-sided Wilcoxon rank-sum test. Introns from the custom SAF file described above were then labelled as belonging to brain-enriched or other protein-coding genes accordingly, and total intronic length per gene was calculated as the sum of all annotated intron lengths. Retroelements and repeat element annotations were obtained from RepeatMasker (hg38) and classified as described above. All intronic repeat elements and pseudogene and retrogene loci were quantified as described above, independently of orientation, deduplicating each retroelement per gene by counting only once an element overlapping multiple introns of the same gene, with its total intronic overlap summed across all introns. Intronic retroelement count included RepeatMasker-annotated transposable elements, processed pseudogenes and retrogenes. Brain-enriched and other genes BED files were intersected and counted (-c) with BED files containing either TE classes, pseudogenes or retrogenes positions, using BEDTools intersect and accounting for strandedness (-s and -S parameters, respectively sense and antisense to the gene). Genes without any retroelement insertion were filtered out and the log10-transformed count was plotted in R (v4.6.1) using ggplot2 (v4.0.3). Three metrics were computed per gene: gene size (kb); total intronic sequence length (bp); the number of unique intronic retroelements. All metrics were compared between brain-enriched and other genes using two-sided Wilcoxon rank-sum tests with continuity correction. Distributions were visualised as combined violin and boxplot figures, with axes on a log10 scale where appropriate. All plots were generated using ggplot2 and ggpubr (v4.0.3).

### Phylogenetic analyses

To identify ZNF638-like sequences we first conducted a BLAST search^58^ of the non-redundant protein sequences and filtered results by 100% query coverage and above 70% sequence identity. The resulting set of 67 sequences was aligned with MAFFT,^59^ and this alignment trimmed (maximum 10% gaps per column) and converted to a Hidden Markov Model (HMM) using *hmmbuild.*^60^ The resulting HMM was used to search the UniRef90 database (May 2023 version) with *hmmsearch* with e-value (<1e-10) and coverage (>10% of the HMM query) cutoffs. The resulting set of 1856 full-length ZNF638/NP220-like sequences was extracted using seqkit^61^ (seqkit grep -f NP220.reduced.list uniref90.fasta.gz > NP220_Uniref90.fasta) and formed the basis for all subsequent analyses. Clustering this dataset with MMseqs2^62^ showed presence of ZNF638-like, MATR3-like, and RBM20-like sequences. To study the evolutionary history of the sequences in the dataset, we created a short HMM corresponding to a single RRM-domain repeat by 3D-aligning the Alphafold-predicted structures^63^ of the RRMs found in ZNF638, MATR3, and RBM20 in Chimera and converting it to sequence alignment and an HMM. We then extracted and aligned all RMM sequences found in the dataset using hmmsearch (-A option). The resulting alignment was filtered to exclude characters that did not match the model (esl-alimask --rf-is-mask), cut off at 50 amino acid minimum length (esl-alimanip --lmin 50) using Easel tools and filtered for redundancy. A unified phylogeny of RRMs found in the dataset was built using RAxML-ng using the Jones-Taylor-Thornton (JTT) model and 100 bootstrap replicates.^64^ It was uploaded to iToL (https://itol.embl.de/tree/13124385235376071781200227) and decorated with taxonomic information and links between RRMs found in the same sequence. ^65^ Using this tree we identified the ZNF638-like subset that clustered together in the phylogeny and showed a consistent pattern of 3 RRMs per sequence. This subset of 503 ZNF683-like sequences was aligned using the ZNF683 HMM and phylogeny constructed using RAxML-ng with the Jones-Taylor-Thornton (JTT) model and 100 bootstrap replicates. The resulting tree was uploaded to iToL (https://itol.embl.de/tree/13124385235445381781647530) and decorated with taxonomic information and domain diagrams.

### Integrated analysis of brain-specific regulatory effects at the *ZNF638* locus

GWAS variants at the *ZNF638* locus were curated from the NHGRI-EBI GWAS Catalog (https://www.ebi.ac.uk/gwas/), focusing on SNPs associated with brain-related and neurological traits, including neurodegenerative diseases and cognitive phenotypes.^66^ Variants were extracted within a ±1 Mb window around *ZNF638* genomic region (hg38: chr2:70,331,782-72,435,061). A total of 18 SNPs were identified and used as a unified reference set for downstream analyses. Pairwise linkage disequilibrium among these variants was assessed using LDlink (https://ldlink.nih.gov/), based on 1000 Genomes Project phased genotype data, with r² and D′ calculated in the European (EUR) population to characterize correlation structure. To evaluate cell-type-specific regulatory effects, expression quantitative trait locus (eQTL) data from the Religious Orders Study and Memory and Aging Project (ROSMAP)^43^ were analyzed across six major brain cell populations, including microglia, inhibitory and excitatory neurons, oligodendrocytes, oligodendrocyte precursor cells, and astrocytes, assessing associations between SNPs and *ZNF638* expression levels. To investigate splicing regulation, sQTL sQTL data from the GTEx project (v8) were queried for associations between the 18 SNP panel and *ZNF638* splicing across all available tissues, with a focus on the three nervous-system tissues in which significant associations were detected, brain-cerebellar hemisphere, brain-cerebellum and nerve-tibial.^46^ Splicing events were defined using intron cluster and exon-exon junction annotations, and effect sizes were represented as normalized effect sizes (NES). In parallel, regulatory predictions were obtained using AlphaGenome to evaluate eQTL-like and sQTL-like effects, including RNA expression, splice junction usage, and splice site usage.^45^ For each SNP and regulatory modality, multiple predictions were collapsed by retaining the strongest effect based on quantile score, while signed raw scores were used to capture direction and magnitude of regulatory impact. All data processing, statistical analyses, and visualization were performed in R (v4.6.1).

### RT-qPCR

Total RNA was extracted using the RNeasy Mini Kit (Qiagen, #74104) with on-column DNase I (Qiagen, #79256) treatment and reversed transcribed using Maxima First Strand cDNA Synthesis kit (Thermo Scientific, K1642). RT-qPCR was performed with 5 ng of cDNA and SYBR Green I Master (Roche Diagnostics, #04887352001) on LightCycler 480 instrument (Roche). Data were analysed using the ΔΔCt method and normalised to housekeeping gene ACTB. Primer sequences are listed in Table 2.

**Table 2.**
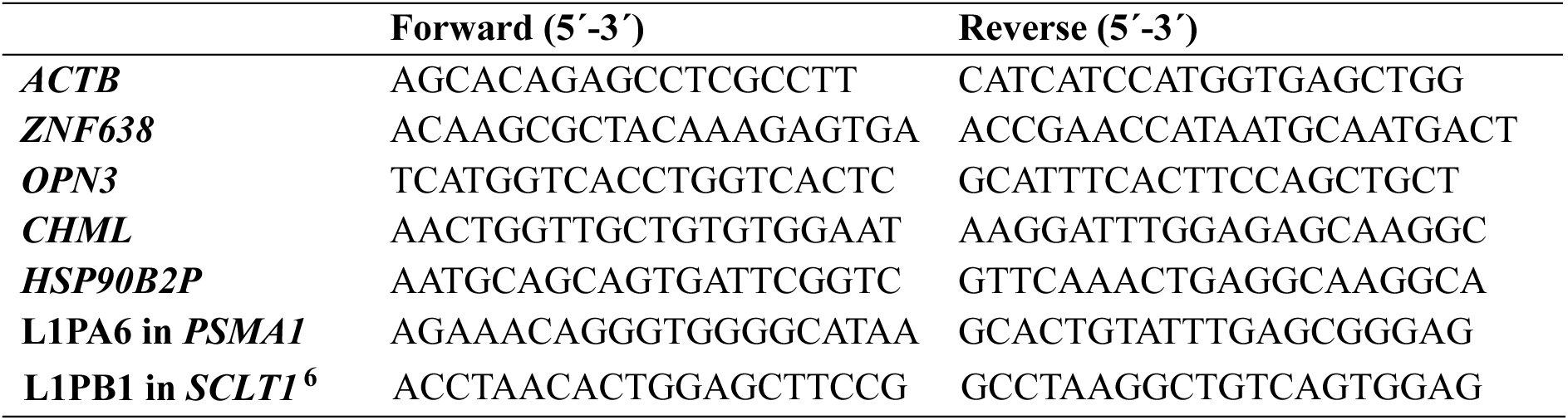
Primers for RT-qPCR and RIP-qPCR.

### Western blot

Cells were lysed using RIPA lysis buffer (Sigma, #R0278) supplemented with 1x cOmplete EDTA-free protease inhibitors (Roche, #4693132001) and benzonase nuclease (1:1000, Sigma, #E1014) for 30 mins on ice, and the cell lysates were centrifuged at 12,000 rpm for 20 mins at 4°C. The resultant supernatant was mixed with 1x NuPAGE LDS sample buffer (Invitrogen, #NP0007) and 1x NuPAGE sample reducing agent (Invitrogen, #NP0009), and incubated for 10 mins at 70°C. Gel samples were separated by SDS-PAGE using precast 4-12% Bis-Tris polyacrylamide gel (Invitrogen, #NP0322BOX) for 45 mins at 200V at room temperature, and transferred to nitrocellulose membrane using premade iBlot 2 transfer stack (Invitrogen, #IB23002) and iBlot 2 gel transfer device (Invitrogen) for 10 mins at 20V. Alternatively, wet transfer was performed to transfer higher molecular weight proteins to nitrocellulose membrane (Thermo Scientific, #88018) using the Mini Trans-Blot Cell (Bio-rad) in Towbin buffer (25 mM Tris, 192 mM glycine, 10% ethanol) overnight at 20V at room temperature. The membrane was rinsed briefly with TBST (1x Tris-buffered saline with 0.1% Tween-20) and blocked with 5% skim milk diluted in TBST (MTBST) for 1 h at room temperature on rocking platform. Membrane was rinsed once with TBST followed by overnight incubation of primary antibody diluted in MTBST (rabbit anti-ZNF638, 1:1000, Merck, #ZRB1186; rabbit anti-HA-tag, 1:1000, Cell Signaling Technology, #3724) at 4°C. The following day, the membrane was washed three times for 10 mins each on shaking platform and then incubated with HRP-conjugated goat anti-rabbit secondary antibody (1:10,000 in MTBST, Invitrogen, #31460). The membrane was washed three times for 10 mins each, and once with TBS before chemiluminescent detection using ECL select detection reagent (Cytiva, #RPN2235) for 5 mins at room temperature in dark. It was imaged on a ChemiDoc MP imaging system (Bio-Rad). Membrane was stripped using Restore PLUS stripping buffer (Thermo Scientific, #46430) with 10-min incubation at room temperature for detection of beta-actin, as a loading control. It was re-blocked with MTBST for 1 h, followed by incubation of HRP-conjugated anti-β-Actin (1:50,000, Sigma, #A3854) for 1 h.

### Immunocytochemistry

Cells cultured on 24-well iBidi plate were gently washed three times with DPBS (-/-) and fixed in 4% paraformaldehyde for 15 mins at room temperature. For cytoplasmic pre-extraction step, cells were washed with cold cytoskeleton (CSK) buffer (10mM HEPES pH 7.0, 100mM NaCl, 300mM sucrose, 3mM MgCl_2_) prior to 2 mins incubation with cold CSK buffer supplemented with 0.1% Triton X-100 and 1x cOmplete protease inhibitors. Cells were then washed once with cold CSK buffer and once with cold PBS before proceeding to fixation step. Cells were then washed three times with DPBS and once with 1x KPBS (KH₂PO₄, K₂HPO₄, NaCl) for 5 mins, followed by 1 h blocking with TKPBS (KPBS with 0.25% Triton X-100) containing 5% normal donkey serum (Sigma, #S30-M). They were incubated overnight at 4°C with primary antibodies (goat anti-SOX2, 1:100, R&D Systems, #AF2018; rabbit anti-NESTIN, 1:100, Abcam, #ab176571; rabbit anti-ZNF638, 1:100, Merck, #ZRB1186; chicken anti-GFP, 1:1000, Abcam, #ab13970; rabbit anti-HA-tag, 1:1000, Cell Signaling Technology, #3724). For negative control, the cells were incubated in TKPBS + 5% NDS only. The next day, cells were washed twice with TKPBS, once with TKPBS + 5% NDS (5 mins each), then incubated with secondary antibodies (donkey anti-rabbit Cy3, Jackson ImmunoResearch Labs, #711-165-152; donkey anti-chicken Alexa488, Jackson ImmunoResearch Labs, #703-546-155; donkey anti-rabbit Alexa647, Jackson ImmunoResearch Labs, #711-605-152; donkey anti-goat Cy3, Jackson ImmunoResearch Labs, #705-165-003;1:500 dilution for all secondary antibodies) for 2 h and DAPI (1:1000, Sigma #D9541) for 5 mins at room temperature. After two KPBS washes for 5 mins each, cells were imaged using fluorescence microscope (Leica) or confocal microscope (Leica Sp8).

### Bulk RNA short-read sequencing

Total RNA was extracted using the RNeasy Mini Kit with on-column DNase I treatment. Libraries for bulk RNA sequencing were generated using Illumina TruSeq Stranded mRNA library preparation kit (polyA selection) and sequenced on a NovaSeq6000 or NovaSeq X Plus (paired end, 2 x 150 bp). The following bioinformatic analyses were done following a workflow based on Pandiloski et al. 2024.^20^

#### Quantification of genic transcripts

Paired-end RNA short reads were aligned against the human genome hg38 using STAR aligner (v2.6.0).^67^ Parameters for the number of allowed multimapping reads (--outFilterMultimapNmax 100) and of allowed number of loci anchors (--winAnchorMultimapNmax 200) were changed from the defaults. The sorted BAM output file was indexed using SAMtools (v1.976).^68^ BamCoverage (v2.4.377)^69^ was used to compute normalised tracks with a scaling factor of reads per kilobase per million (RPKM). Reads from the BAM files were quantified over the gencode-sorted genomic regions for hg38 by running featureCounts (v1.6.378).^70^ Read strandedness was tracked using parameter -s2.

#### Quantification of transposable element transcripts

Using STAR (v2.6.0) with parameters --outFilterMultimapNmax 1 and --outFilterMismatchNoverLmax 0.03, allowing for a mismatch ratio of 0.03, uniquely mapping reads were filtered and compile into BAM files. The BAM files were indexed using SAMtools (v1.9) and coverage tracks were computed using bamCoverage from deepTools (v2.4.3), to which an RPKM scaling factor was applied. Uniquely mapped reads were quantified using featureCounts (v1.6.3), forcing strandedness with parameter -s2. Similarly to the gene quantification process, a multimapping reads analysis was also performed on paired-end RNA reads. BAMs obtained from both approaches were quantified employing the TEtranscripts pipeline (v2.0.342).^48^ Both the uniquely and multimapped reads were quantified over a publicly available GTF file curated by the developers of TEtranscripts.

#### Differential expression analyses

The read counts from featureCounts and TEtranscripts were used as input to DESeq2 (v1.38.379)^71^ to perform genes and TEs differential expression analysis. DESeq2 was conducted with default parameters using median-of-ratios-normalised counts. The mean of normalized counts per condition, to which a pseudo count of 0.5 was added, were log2-transformed and plotted under R (v4.6.1).

#### CUT&RUN

Two CUT&RUN protocols were performed depending on the targets. A standard CUT&RUN was used for profiling histone modifications (H3K4me3 and H3K9me3), and crosslinked protocol to profile MORC2 in control and CRISPRi-modified hNPCs.

#### Standard CUT&RUN

The protocol has been previously described.^72^ Briefly, 500k cells were washed three times with wash buffer (20 mM HEPES pH 7.9, 150 mM NaCl, 0.5 mM Spermidine, 1x cOmplete protease inhibitors) and centrifuged for 3 mins at 600 x g, followed by incubation with 10 µL Concanavalin A-coated beads (Polysciences, #86057) that were pre-activated with binding buffer (20 mM HEPES pH7.9, 10 mM KCl, 1 mM CaCl_2_, 1 mM MnCl_2_, for 10 mins with end-to-end rotation. Bead-bound cells were incubated with antibody buffer (20 mM HEPES pH7.9, 150 mM NaCl, 0.5 mM Spermidine, 0.05% w/v Digitonin, 2 mM EDTA, 1x cOmplete protease inhibitors) containing primary antibody (goat anti-rabbit IgG, 1:100, Abcam, #ab97047; rabbit anti-H3K4me3, 1:100, Active Motif, #39159; rabbit anti-H3K9me3, 1:100, Abcam, #ab8898), on gentle rocking platform overnight at 4°C. The next day, bead-bound cells were washed twice with digitonin buffer (20 mM HEPES pH 7.9, 150 mM NaCl, 0.5 mM Spermidine, 0.05% w/v Digitonin, 1x cOmplete protease inhibitors) and incubated in digitonin buffer containing 700 ng/mL pAG-MNase enzyme on gentle rocking platform for 1 h at 4°C. Beads were washed twice, resuspended in 100 µL digitonin buffer and chilled to 0°C for 5 mins. MNase digestion was activated by the addition of 2 mM CaCl_2_ for 30 mins at 0°C. The reaction was quenched with 100 µL stop buffer (350 mM NaCl, 20 mM EDTA, 4 mM EGTA, 0.05% Digitonin, 50 ng/mL Glycogen, 50 ng/mL RNase A) and incubated for 30 mins at 37°C to release genomic fragments. The fragments from supernatant were purified with NucleoSpin PCR clean-up columns (Macherey-Nagel, #740609).

#### Crosslinked CUT&RUN

The protocol was the same as above with additional crosslinking step and different buffer compositions. Briefly, 900k to 1M cells were crosslinked with 1% formaldehyde (diluted with culture media, Thermo Scientific, #28906) for 1 min. Cells were washed three times with wash buffer (20 mM HEPES pH7.9, 150 mM NaCl, 0.5 mM Spermidine, 1% Triton X-100, 0.05% SDS, 1x cOmplete protease inhibitors) and centrifuged for 3 mins at 1000 x g. Cell were then incubated with 10 µL pre-activated Concanavalin A-coated beads for 10 mins with end-to-end rotation, followed by incubation with antibody buffer (20 mM HEPES pH7.9, 150 mM NaCl, 0.5 mM Spermidine, 1% Triton X-100, 0.05% SDS, 0.05% w/v Digitonin, 2 mM EDTA, 1x cOmplete protease inhibitors) containing primary antibody (rabbit anti-MORC2, 1:50, Bethyl, #A300-149A; goat anti-rabbit IgG, 1:100, Abcam, #ab97047), on gentle rocking platform overnight at 4°C. The next day, bead-bound cells were washed twice with digitonin buffer (20 mM HEPES pH7.9, 150 mM NaCl, 0.5 mM Spermidine, 1% Triton X-100, 0.05% SDS, 0.05% w/v Digitonin, 1x cOmplete protease inhibitors) and incubated in digitonin buffer containing 700 ng/mL pAG-MNase enzyme on gentle rocking platform for 1 h at 4°C. Beads were washed twice, resuspended in digitonin buffer and chilled to 0 °C for 5 mins. MNase digestion was activated with 2 mM CaCl_2_ and quenched with stop buffer. Following the release of genomic fragments at 37 °C, crosslinking was reversed with addition of 0.09% SDS and 0.22 mg/mL Proteinase K (Thermo Scientific, #EO0491). The fragments from supernatant were then purified with with NucleoSpin PCR clean-up columns.

#### CUT&RUN sequencing analysis

Sequencing libraries were prepared using the Hyperprep kit with unique dual indexed adapters (KAPA), pooled and sequenced on a Nextseq500 platform (Illumina). Paired-end reads (2 x 75 bp) were aligned against hg38 using bowtie2 (v2.4.5)^73^ with the following parameters: –local –very-sensitive-local, –no-mixed, –no-discordant, –phred33, -I 10 and -X 700. Using SAMtools (v1.9) the outputs were converted to BAM files and filtered for uniquely mapping reads by selecting reads with a mapping quality of 10 (MAPQ10). BAM files were used to create coverage tracks using bamCoverage command from deepTools (v2.4.3) and normalized with RPKM scaling factor. The coverage tracks were visualized with Integrative Genomics Viewer (IGV).^74^ DNA binding protein peak calling was performed using HOMER findPeaks command (v4.10)^75^ with parameter –style histone, allowing for detection of peaks with variable lengths. Non-canonical chromosomes were filtered out from the analysis thereon. Additionally, H3K9me3 peaks inferior to 1 kb were also filtered out from the reminder of the analysis. The peak calling analysis was performed both on control and CRISPRi conditions. Baseline (control) and knockdown (CRISPRi) peak signals were concatenated, and tag directories were created with HOMER’s makeTagDirectory (v4.10) with standard parameters. Finally, the differential peak enrichment was computed using SEACR peak calling output into HOMER’s getDifferentialPeaks. The fold-change threshold for getDifferentialPeaks was set at 3 (-F 3) while the rest of the parameters were kept at default setting. Heatmap matrices were computed using DeepTools’ computeMatrix (v2.5.4) and plotted using plotHeatmap.

### Co-immunoprecipitation

Cells were lysed in cell lysis buffer (10 mM HEPES pH 7.5, 0.1% IGEPAL, 1.5 mM MgCl_2_, 10 mM KCl, 1x cOmplete protease inhibitors) for 10 mins on ice. After 5-min centrifugation at 1000 x g at 4°C, the nuclear pellets were resuspended in nuclear lysis buffer (50 mM Trizma-HCl pH 8.0, 150 mM NaCl, 1% Triton X-100, 1x cOmplete protease inhibitors) supplemented with benzonase (1:1000, Millipore, #E1014) and incubated for 30 mins on ice. The insoluble faction was removed by centrifugation at 17,000 x g for 10 mins at 4°C. Nuclear lysates were immunoprecipitated with Pierce anti-HA magnetic beads (Thermo Scientific, #88836) overnight at 4°C. Beads were washed three times with nuclear lysis buffer and eluted by heating in 1x LDS sample buffer and 1x reducing agent for 10 mins at 70°C. The proteins were separated on SDS-PAGE gels and analysed by Western blot. The primary antibodies used includes rabbit anti-HA-tag, 1:1000, Cell Signaling Technology, #3724; rabbit anti-MPP8, 1:5000, Proteintech, #16796-1-AP; rabbit anti-H3K9me3, 1:1000, Abcam, #ab8898.

### Native RNA immunoprecipitation

#### Native RIP-qPCR

Cells from 10 cm culture dish were collected and lysed in cell lysis buffer (10 mM HEPES pH 7.5, 0.1% IGEPAL, 1.5 mM MgCl_2_, 10 mM KCl, 1x cOmplete protease inhibitors) for 10 mins on ice. The nuclear pellets were isolated after centrifugation for 5 mins at 1000 x g at 4°C and lysed in RIP buffer (50 mM Trizma-HCl pH 8.0, 150 mM NaCl, 1% Triton X-100, 1x cOmplete protease inhibitors, 100 U/mL SUPERaseIn RNase inhibitor (Thermo Scientific, #AM2694)). The nuclear fraction was treated with DNase I (Qiagen) sonicated for 10 mins (5 s ON and 30 s OFF, 10% amplitude) with probe sonicator (Branson Ultrasonics sonifier). The insoluble material was removed by centrifugation at 17,000 x g for 10 mins at 4°C. Nuclear lysates were immunoprecipitated with Pierce anti-HA magnetic beads overnight at 4°C. Beads were washed four times with wash buffer (50 mM Trizma-HCl pH 8.0, 150 mM NaCl, 0.1% Triton X-100, 1x cOmplete protease inhibitors, 10 U/mL SUPERaseIn RNase inhibitor). RNA was isolated from beads, including input samples, with TRIzol (Invitrogen, #15596-026) for 5 mins at room temperature. Beads were separated following TRIzol and continued with 2-3 mins chloroform incubation and maximum centrifugation at 4°C. Aqueous phase was mixed with 1 volume of 70% ethanol and loaded onto RNeasy mini columns. RNA was purified according to manufacturer’s instructions with on-column DNase I treatment, and reverse transcribed using Maxima First Strand cDNA Synthesis kit. Quantification by qPCR was performed with SYBR Green I Master on LightCycler 480 instrument. The fold enrichments were calculated after normalisation to the input samples. Primer sequences are listed in Table 2.

#### Native RIP-seq

Libraries were prepared from immunoprecipitated RNA using the SMARTer Stranded Total RNA-seq Kit v3 – Pico Input Mammalian (Takara Bio, #634486), according to the manufacturer’s instructions. The steps included depletion of ribosomal RNA and quality check with Bioanalyzer. The final libraries were sequenced on NovaSeq X Plus (Illumina) as paired-end 2 x 150 bp.

#### Native RIP-seq analysis

Paired-end RNA short reads were aligned to hg38 reference genome using STAR aligner. Alignments were performed to obtain both multi-mapped and uniquely mapped reads using --outFilterMultimapNmax 100 --winAnchorMultimapNmax 200 and --outFilterMultimapNmax 1, respectively. Aligned BAM files were sorted and converted to BigWig using BamCoverage from DeepTools with RPKM as the normalisation method. Using DeepTools bigwigCompare, the signal from the EV was subtracted from its corresponding ZNF638-WT and ZNF638-dRS replicates. The RPKM difference was plotted using plotHeatmap over the region of interest, with the following parameters: 6 kb gene body, 2 kb upstream and downstream regions, and --missingDataAsZero. Read counting was performed with featureCounts from Subreads (v2.1.1) on uniquely-mapped reads for both genes and TEs using the hg38 Gencode annotation and RepeatMasker. Strandedness was accounted for by using the parameter -s 2. For the differential ZNF638-RNA association analysis, gene and TE uniquely mapped read count datasets were merged by sample and processed with DESeq using the median of ratios. The complete DESeq object was subsequently filtered for retroelements (retrotransposons, retrogenes and processed pseudogenes) greater than 1 kb and segmented into three contrasts: ZNF638-WT vs EV, ZNF638-dRS vs EV and ZNF638-WT vs ZNF638-dRS. Alternatively, multi-mapped reads were submitted to TECount from TEtranscripts (v2.2.3) for family-level read counts.

## Data and code availability

There are no restrictions in data availability. The RNA and DNA sequencing data presented in this study have been deposited at GEOs: GSEXXXXXX. (Bulk RNA-seq, CUT&RUN, RIP-seq) and are publicly available. Any additional information required is available from the corresponding author.

## Author contributions

ALCO, SK and CHD conceived and designed the study. ALCO, SK, FD, EP, AK and ST performed experimental work. SK, NP, AL and EP performed computational analysis of the genomic distribution of retroelements and functional genomic experiments in the hNPC model. MPK, LK and MJ analysed public datasets related to genetic associations of the *ZNF638* locus with neurological traits. DMP performed phylogenetic analysis. ALCO assembled the figures. ALCO, AL and CHD wrote the manuscript with contributions from all authors. MJ and CHD supervised the study and acquired funding. All authors reviewed the final version.

## Acknowledgements

We thank Jenny Johansson and Anna Hammarberg for technical assistance related to sequencing library preparation and FACS protocols, respectively, Steven Henikoff for the gift of the plasmid (Addgene #123461) for in house production of the pAG-MNase used in CUT&RUN experiments, Stephen Goff for the lentiviral vector for HA-ZNF638 expression, and Anna Falk for hNPC cell lines. We thank Giulia Saredi for insightful comments on the study and all members of the EpiCD lab for support. We acknowledge the Center for Translational Genomics (CTG) at Lund University for providing expertise and service with Illumina sequencing. This project has been made possible in part by grant 2023-331773 to C.H.D. from the Chan Zuckerberg Initiative DAF, an advised fund of the Silicon Valley Community Foundation. This work was supported by the Swedish Government Initiative for Strategic Research Areas (StemTherapy) and grants from the Swedish Research Council (Vetenskapsrådet, 2021-03494 to C.H.D., 2022-00650 to M.J.), the Brain Foundation (Hjärnfonden, FO2025-0327 to C.H.D., FO2024-0271 to M.J.), the Neurology Foundation (Neurofonden, project grants to C.H.D.), the Swedish Society for Medical Research (SSMF, S19-0100 and CG-25-0150-B to C.H.D.), the Bente-Rexed-Gerstedt Foundation (salary support to C.H.D.), the Knut and Alice Wallenberg Foundation (2019.0089 to M.J.) and the European Research Council (grant agreement No. 818170 to M.J.).

## Supplementary Figures

**Supplementary Figure 1.**
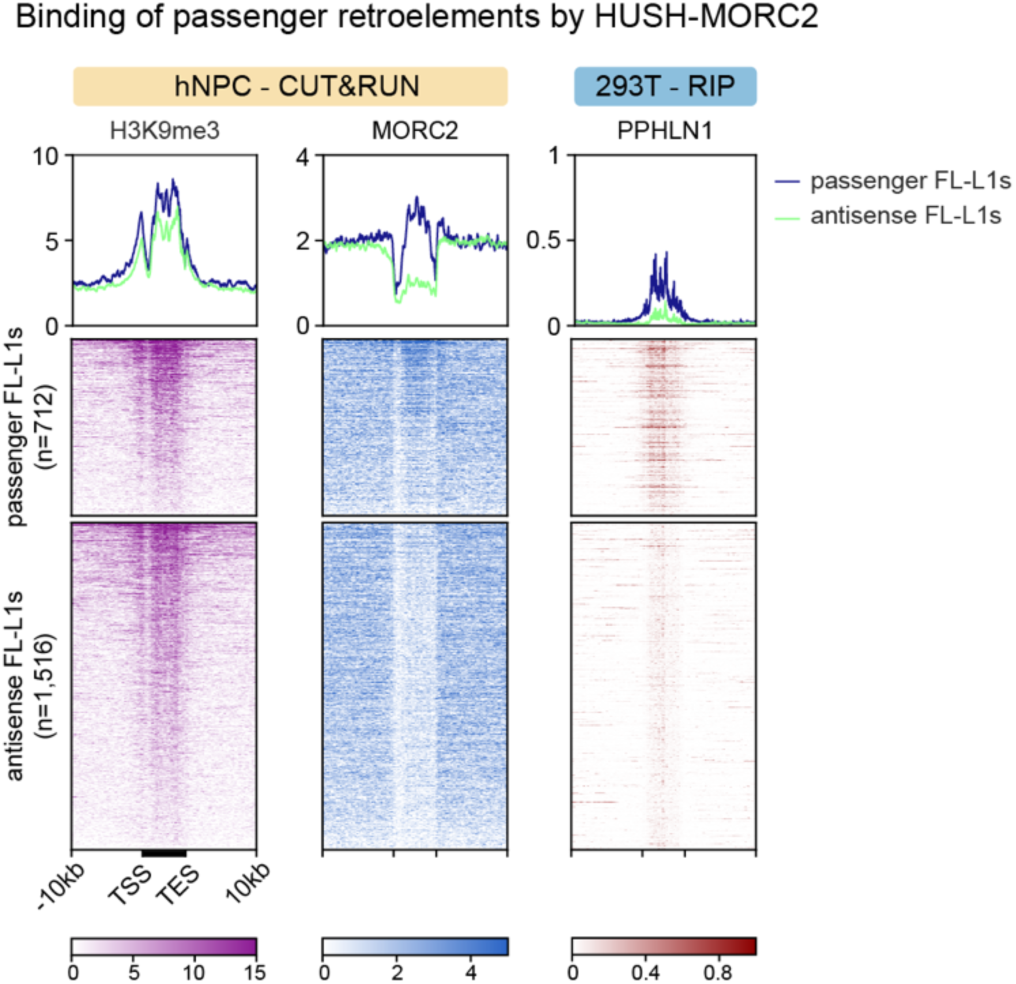
Regulation of passenger retroelements by HUSH-MORC2. Heatmaps showing H3K9me3 and MORC2 CUT&RUN signals in hNPCs and Periphilin (PPHLN1) RIP-seq signal in HEK293T cells, over passenger full-length L1s (FL-L1s >6 kb; n=712) and antisense FL-L1s (n=1,516). Displayed are the genomic regions spanning 10 kb upstream and downstream of the FL-L1s (black bar) transcription start site (TSS) and transcription end site (TES), respectively.

**Supplementary Figure 2.**
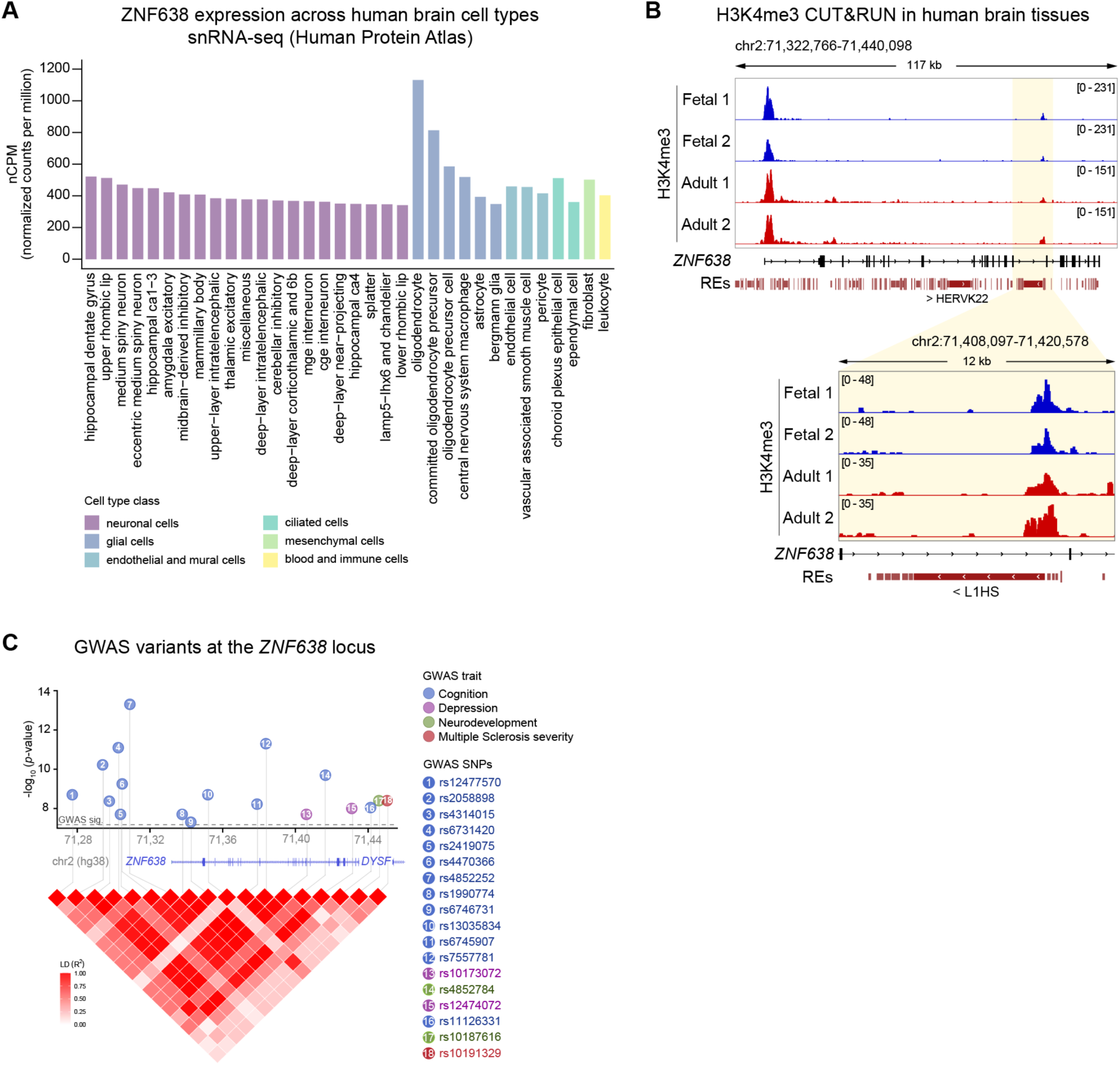
Expression and genetic analysis of *ZNF638* in the human brain. **(A**) Normalised ZNF638 expression in human brain cell types from single nuclei RNA sequencing (snRNA-seq) in 34 cluster types from 11 brain regions and grouped into 6 cell type classes.^39^ **(B)** Genome browser tracks at the *ZNF638* locus showing H3K4me3 profile with CUT&RUN in bulk fetal tissue and fluorescence-activated nuclear sorted (FANS) neurons from post-mortem brain tissues and zoom-in tracks showing active antisense L1HS located in the intron of *ZNF638*.^40^ **(C)** Linkage disequilibrium (LD) blocks at *ZNF638* GWAS variants associated with neurological traits.

**Supplementary Figure 3.**
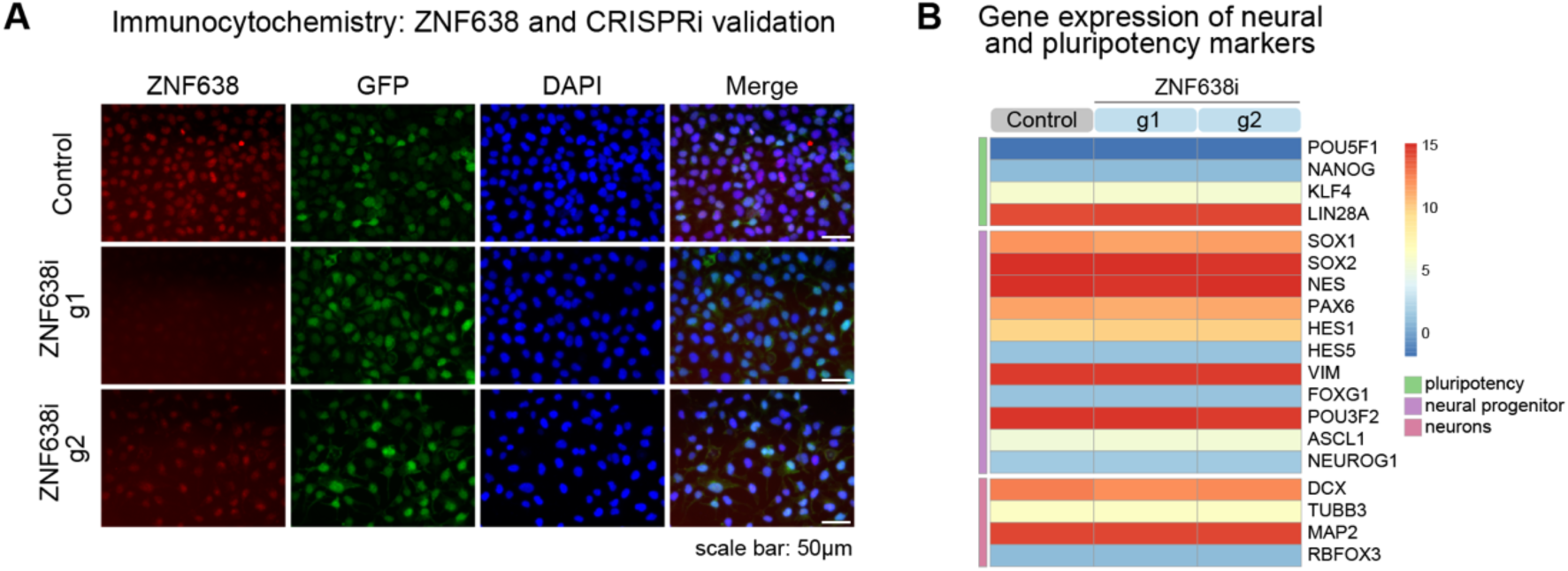
Additional validation of ZNF638 CRISPRi hNPCs. **(A)** Immunocytochemistry of transduced hNPCs assessing the expression of ZNF638 and GFP as a reporter for the CRISPRi efficiency. **(B)** Heatmap of normalised average log2-transformed read counts of selected pluripotency, neural progenitor and neuronal markers in ZNF638 CRISPRi and control hNPCs.

**Supplementary Figure 4.**
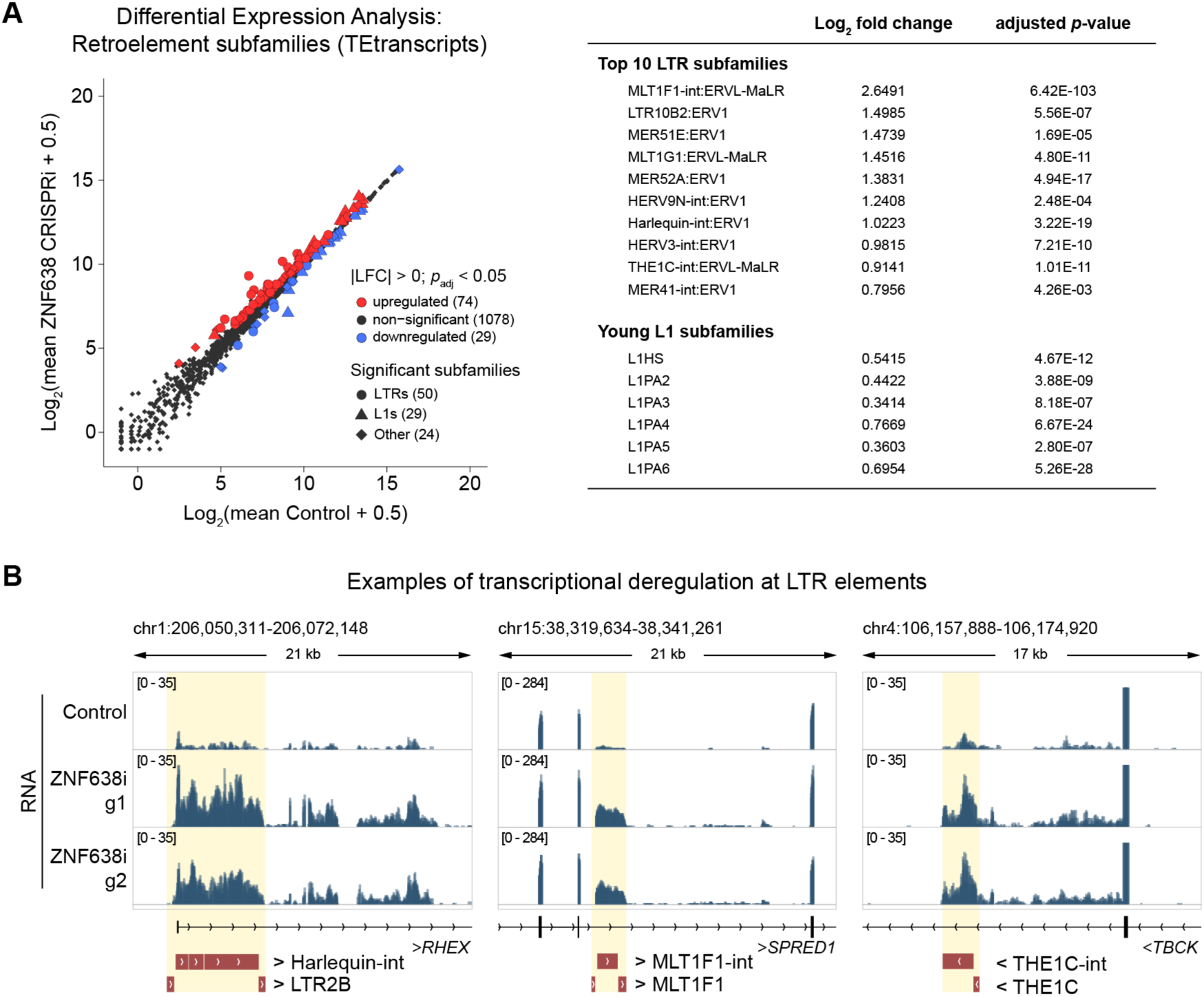
LTR transcriptional regulation by ZNF638. **(A)** Mean plot (left) showing differential expression analysis (DEA) of individual retroelement (RE) subfamilies in ZNF638 CRISRPi (n=6) versus control (n=3). Retroelement with |log2 fold change| >0 and *p*adj <0.05 are highlighted. Table (right) showing the top 10 LTR element and young L1 subfamilies. **(B)** Genome browser tracks illustrating examples of transcriptional deregulation at passenger LTR elements in ZNF638 CRISPRi hNPCs.

**Supplementary Figure 5.**
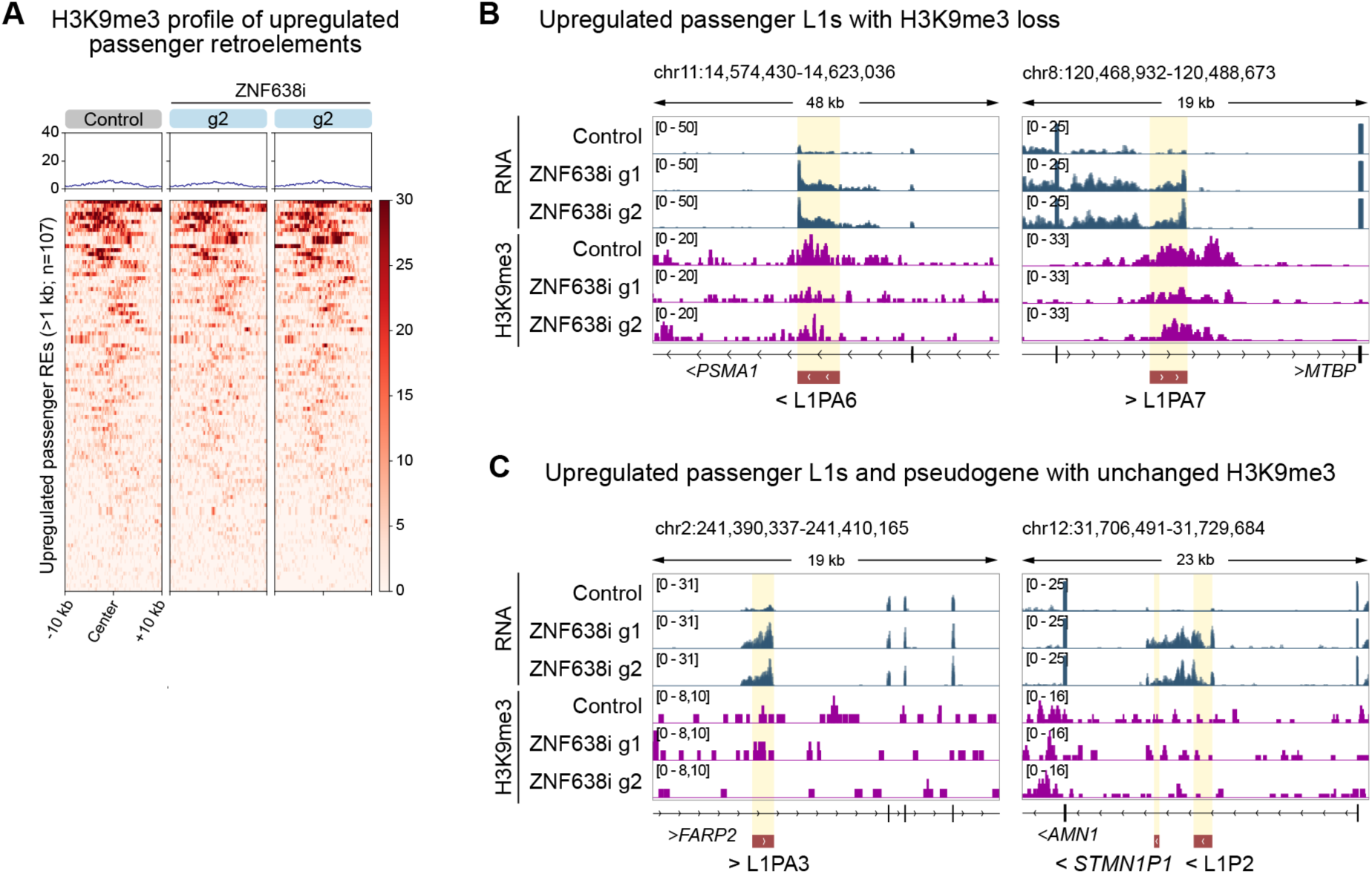
Distinct heterochromatin and transcriptional changes upon ZNF638 CRISPRi at intronic retroelements. **(A**) Heatmap showing H3K9me3 CUT&RUN signal in ZNF638 CRISPRi and control hNPCs, plotted over upregulated passenger retroelements (REs >1 kb; n=258). Displayed are the genomic regions 10 kb upstream and downstream from the peak centre. **(B)** Genome browser tracks showing examples of differentially upregulated passenger L1s with H3K9me3 loss in ZNF638 CRISPRi. **(C)** Genome browser tracks showing examples of differentially upregulated passenger L1s and pseudogene with unchanged H3K9me3 signals in ZNF638 CRISPRi and control hNPCs.

**Supplementary Figure 6.**
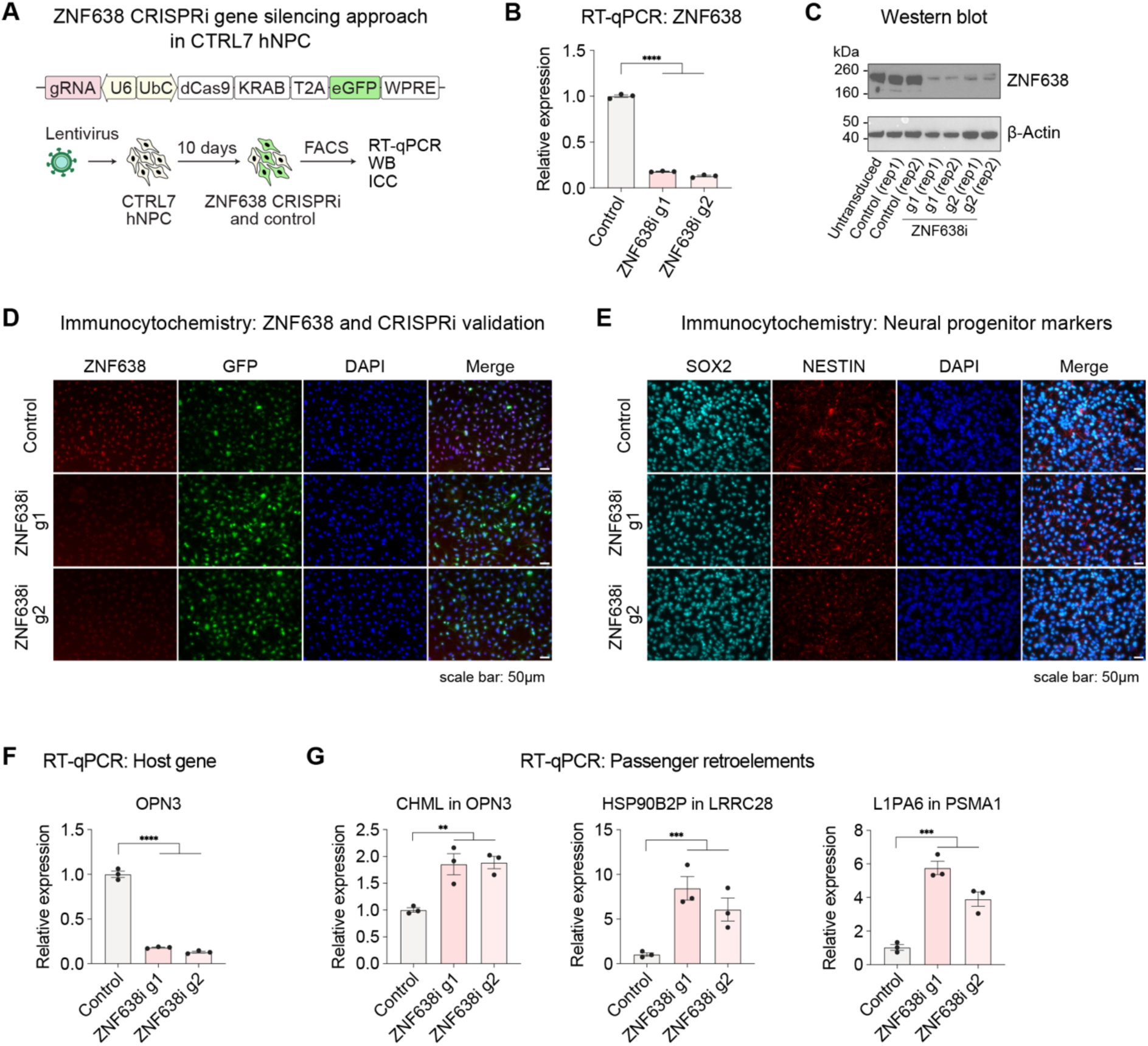
**ZNF638 CRISPRi in a second genetic background. (**A) Schematic of CRISPRi experimental workflow to silence ZNF638 in CTRL7 hNPCs. **(B)** ZNF638 mRNA expression level with reverse transcription-quantitative polymerase chain reaction (RT-qPCR), in two lines of ZNF638 CRISPRi generated with two gRNAs (g1 and g2) compared to non-targeting control. **(C)** ZNF638 protein expression with Western blot. **(D)** Immunocytochemistry of transduced hNPCs assessing the expression of ZNF638 and GFP as a reporter for the CRISPRi efficiency. **(E)** Immunocytochemistry of transduced hNPCs assessing the expression of neural progenitor markers SOX2 and NESTIN.

**Supplementary Figure 7.**
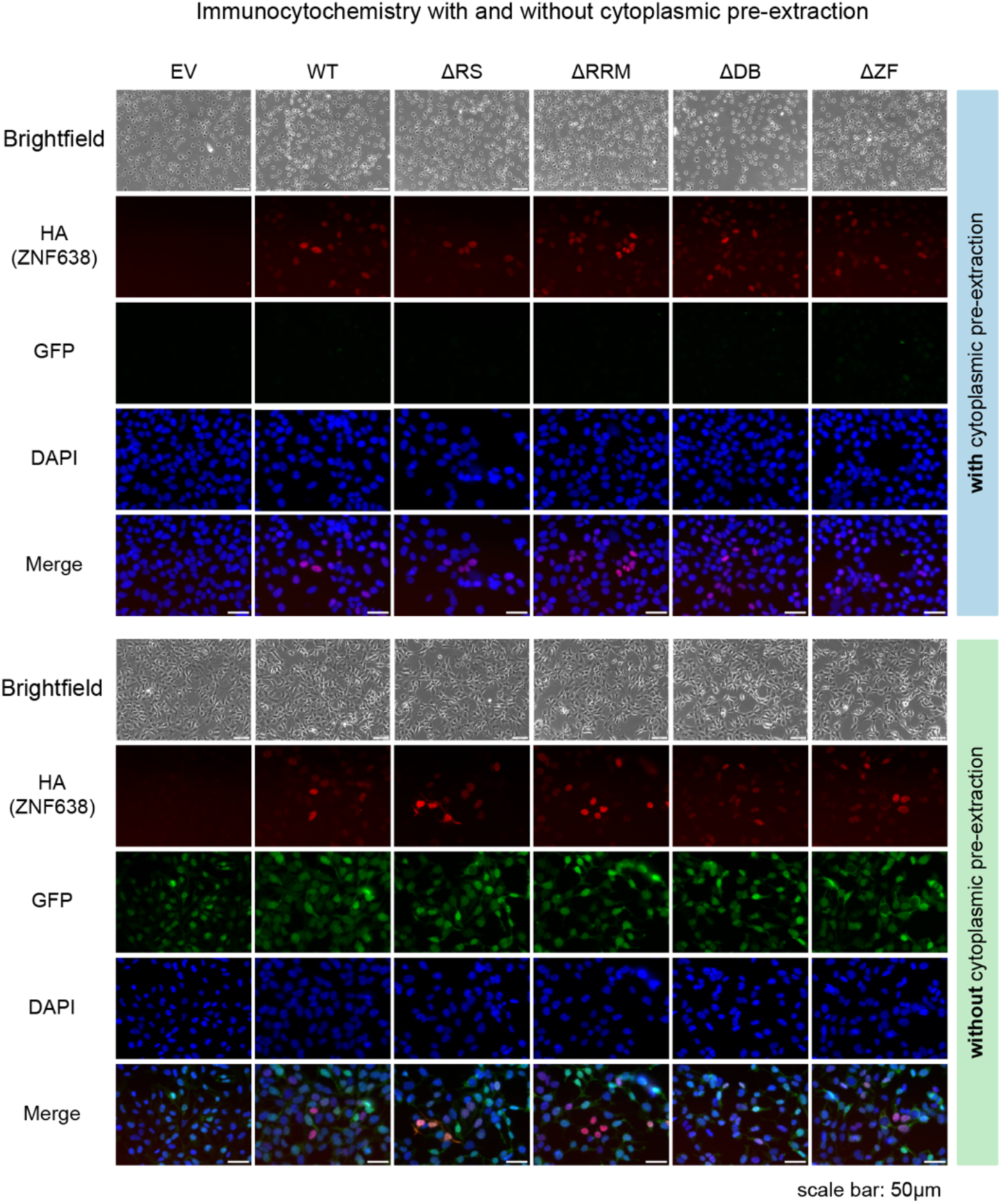
Validation of ZNF638 localization in complementation lines. Immunocytochemistry with and without cytoplasmic pre-extraction assessing the expression of HA-tagged ZNF638 and GFP as the control for soluble cytoplasmic fraction.

**Supplementary Figure 8.**
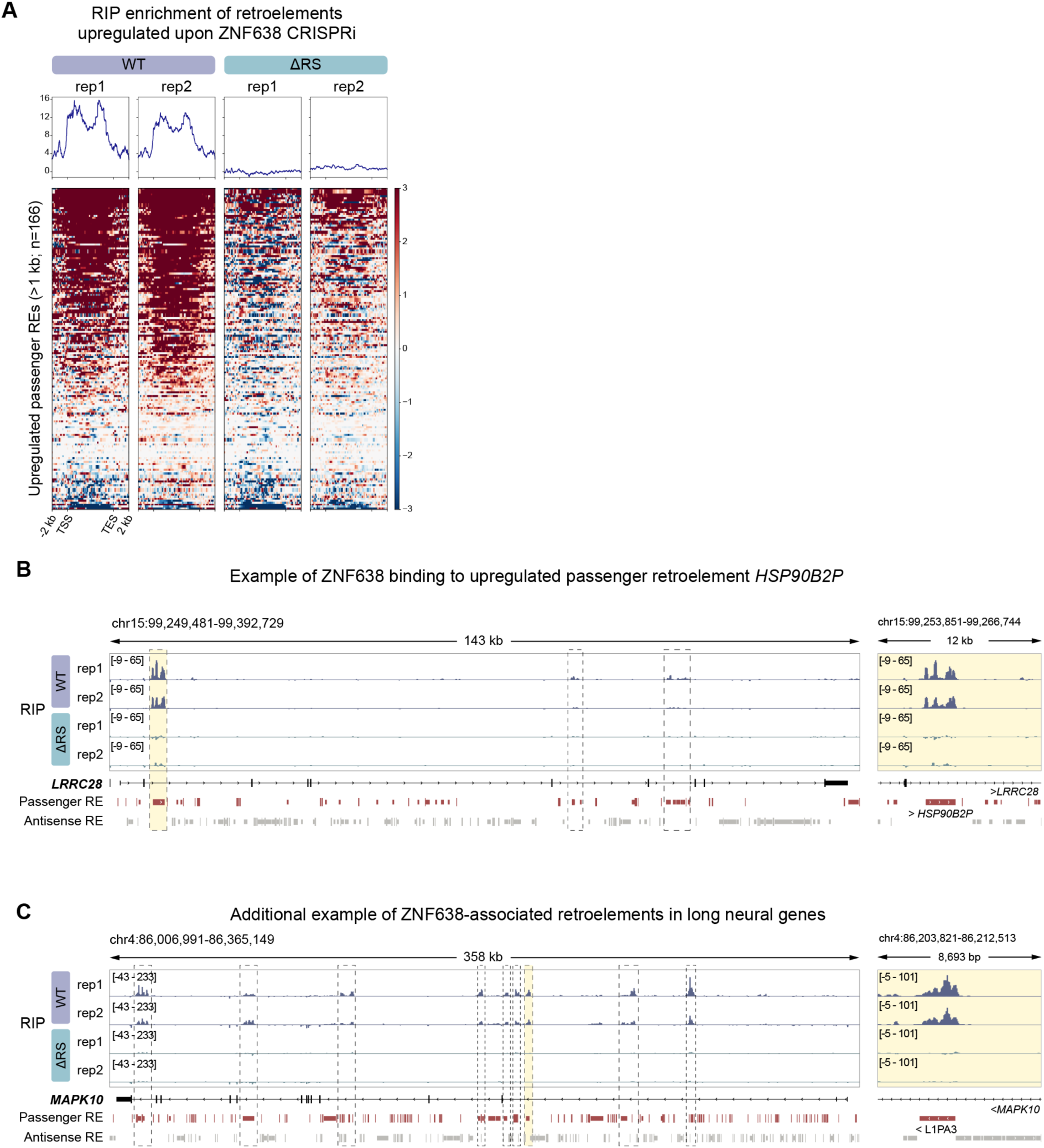
Additional analysis of HA-ZNF638 RIP-seq. **(A)** Heatmaps showing RIP enrichment signal in WT and dRS versus EV, over upregulated REs (>1 kb) upon ZNF638 CRISPRi. Displayed are the genomic regions 2 kb upstream from the element’s transcription start site (TSS) and 2 kb downstream of the element’s transcription end site (TES). Plotted is the arithmetic difference of RPKM-normalized signal relative to empty vector controls for each experiment. **(B)** Genome browser example of HA-ZNF638 RIP-seq signal at the *LRRC28* gene containing passenger processed pseudogene *HSP90B2P*, upregulated in ZNF638 CRISPRi. Note that the gene is on the + DNA strand. **(C)** Genome browser example of HA-ZNF638 RIP-seq signal at long neural gene *MAPK10*. Also shown are intronic retroelement annotations (passenger/sense shown in red; antisense shown in grey). Note that the gene is on the – DNA strand.

**Supplementary Figure 9.**
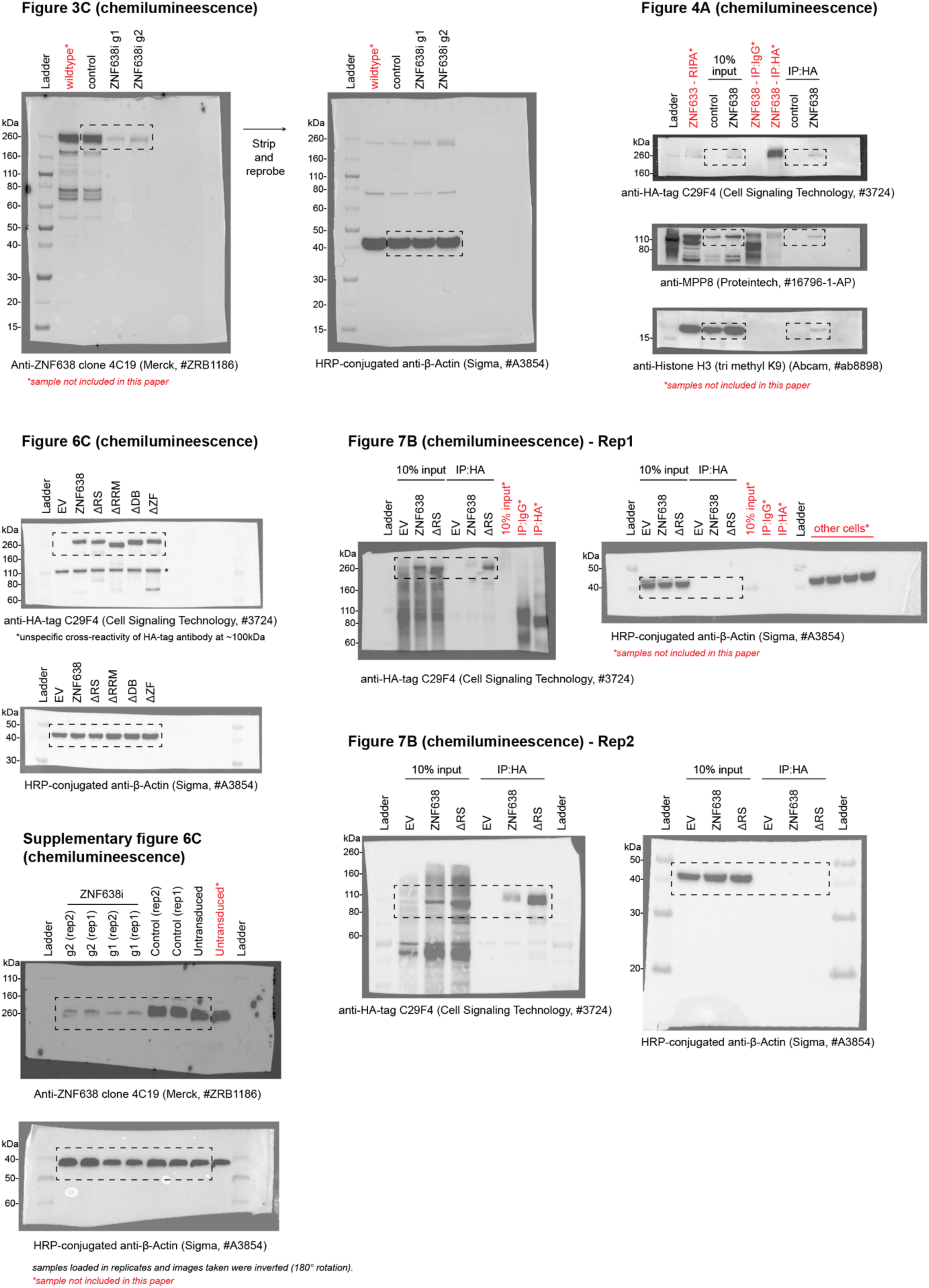
Uncropped Western blots from this study. Shown are blots from the samples in the given figures. Samples not included in this study are indicated in red.

## Notes

### Competing Interest Statement

The authors have declared no competing interest.

